# Transformation of orientation coding along the ventral visual system

**DOI:** 10.64898/2026.11.30.769001

**Authors:** Mrittika Dey, Andrea I. Costantino, Jolien P. Schuurmans, Valérie Goffaux

**Affiliations:** Psychological Sciences Research Institute, UCLouvain, Belgium; Institute of Neuroscience, UCLouvain, Belgium; Department of Brain and Cognition, KU Leuven, Belgium; Leuven Brain Institute, Leuven, Belgium

**Keywords:** orientation coding, face perception, ventral visual hierarchy, behavioral relevance, representational similarity analysis, fMRI

## Abstract

Orientation is typically considered a low-level feature processed in primary visual cortex (V1). Yet in natural images, some orientations carry more useful cues for behavior than others. For example, identifying upright faces relies preferentially on horizontally-oriented face information. The high-level face-preferring fusiform face area (FFA) also responds most strongly to horizontal orientations in upright faces. This suggests that low-level features are not discarded at higher stages, as assumed by feedforward pooling models, but transformed to support behavior. How this transformation unfolds along the visual hierarchy remains unclear. Using fMRI and representational similarity analysis, we tracked how orientation coding changes from V1 to FFA. Subjects viewed upright, inverted, and phase-scrambled faces, each retaining contrast energy in a single orientation band (0°-150°, 30° steps). Inversion and scrambling preserved orientation content but reduced and eliminated, respectively, the informativeness of horizontal cues. V1 orientation coding did not depend on informativeness. Along the visual hierarchy, representational geometry increasingly emphasized the most informative content, horizontal orientation in upright faces. By contrast, horizontal content in inverted or scrambled faces and other orientations in upright faces did not gain such prominence. Low-level features thus gain prominence along the hierarchy when they carry useful cues for behavior.

## Introduction

Visual object recognition is supported by a complex chain of processing across the ventral occipitotemporal cortex. This processing is thought to form a hierarchy, with representational complexity increasing from posterior to anterior brain regions^1^. At the lowest cortical level, the primary visual cortex (V1) encodes local contrast along basic dimensions such as orientation and spatial frequency^2,3^. As signals propagate downstream, receptive fields expand and neuronal selectivity increases in complexity — from basic low-level properties in V1, through shape boundaries and curvature in mid-level areas, to category-level selectivity for faces and scenes in the inferotemporal cortex^4,5^. This hierarchical shift in representational structure along the ventral stream is thought to result from a progressive feedforward pooling, where low-level features are combined into more complex features as visual signals travel to more anterior visual regions^2,6–8^. In this framework, features coded at a given level are irreversibly aggregated as they reach a higher computational level, making the latter tolerant to lower-level feature variation^9,10^.

However, recent evidence suggests that low-level, fundamental visual features such as orientation and spatial frequency are retained throughout the ventral visual hierarchy. Using fMRI in macaques, Karami et al.^11^ demonstrated that orientation can be decoded from distributed activity patterns across both low- and high-level visual areas. In humans, high-level category-selective regions show systematic biases toward low-level visual features that are typically associated with images of their preferred stimulus class^12^. For example, the scene-preferring parahippocampal place area (PPA) shows enhanced responses to cardinal orientations^13^, while the face-preferring fusiform face area (FFA) shows enhanced responses to the horizontal orientation range of human face images^14^. Yet low-level features also differ in how much information they carry for behavior. In faces, horizontal content carries the richest and most stable information for viewpoint-tolerant recognition of face identity^15–17^. These biases may then reflect a transformation of orientation coding along the hierarchy to retain behaviorally relevant orientations. This would fit a broader view that ventral stream representations are organized around visual properties that are informative for behavior^18–21^.

How orientation coding changes along the ventral visual hierarchy remains unclear. Orientation coding is typically studied with simple artificial (grating or Gabor) stimuli in which contrast is modulated at a specific orientation and spatial frequency^11^. Such stimuli strongly engage orientation-selective cells in V1, but lack the semantic content that drives high-level category-selective regions. Another approach uses image-computable models to study orientation coding in naturalistic images. These models decompose images using filters designed to mimic V1, such as Gabor filters or steerable pyramids^22,23^. They encode the orientation content of the input and capture which orientations are prevalent in an image. Such models can therefore reveal that the brain tracks the feature statistics of an image, but not whether the coding of these features also depends on how informative they are for behavior. Tracking how orientation coding changes along the visual hierarchy thus requires stimuli that restrict orientation within meaningful images, and separate the informativeness of an orientation from its prevalence in the image.

To isolate orientation within meaningful images, we used face images filtered in the Fourier domain to retain contrast energy within a single orientation band^14–16,24,25^. Retaining both orientation content and high-level semantic information within the same stimuli allowed us to engage regions spanning the ventral visual hierarchy, from low-level visual regions encoding orientation (V1, V2) through intermediate shape-processing stages such as V4 and lateral occipital complex (LOC), to face-preferring regions such as occipital face area (OFA) and FFA. The scene-preferring PPA served as a control region. To vary the informativeness of orientation while keeping its content constant, orientation-filtered faces were presented either upright, inverted, or scrambled. In upright faces, horizontal content is the most behaviorally informative for face identity recognition^15,16,25^. Face inversion is a well-established manipulation that disrupts high-level face processing^26–28^. Although inverted faces are matched to upright faces in overall orientation energy and shape content, and are still perceived as faces, inversion abolishes horizontal tuning of face identification^25^. Scrambling, by contrast, disrupts shape structure and meaning while preserving low-level image properties, such as global luminance, contrast, orientation content, and spatial frequency composition^29,30^. Horizontal content thus carries equal energy across all three stimulus types, but is behaviorally informative only in upright faces.

To track how orientation coding changes across the visual hierarchy, we used representational similarity analysis (RSA)^31^. For each region, we built representational dissimilarity matrices (RDMs) from activation patterns, capturing how differently the region represents each pair of stimulus conditions. This allowed us to compare how each region organizes orientation content across upright, inverted, and scrambled faces. We hypothesized that a transformation favoring behaviorally informative content would make horizontal orientation increasingly prominent along the hierarchy, but for upright faces only. We tested this hypothesis with three “Horizontal Special” models (Horizontal Upright, Horizontal Inverted, Horizontal Scrambled). Each predicted that horizontally filtered images of one stimulus type would be separated from all other conditions. Only Horizontal Upright reflected our hypothesis, while the other two served as controls.

To test whether the Horizontal Special models explained neural geometry beyond more general stimulus properties, we included three groups of base models. Each group targeted a different stimulus property that might shape the neural response. “Orientation Effects” models described generic orientation coding, such as veridical orientation and the distinction between cardinal and oblique orientations. “Image Statistics” models captured low- and mid-level image properties (pixel values, Fourier energy, and texture). “Image Class” models distinguished either upright, inverted, and scrambled faces, or intact from scrambled faces. We fit all models together in a ridge regression to estimate how much each stimulus property contributed to the neural geometry. We then asked whether informativeness shaped orientation coding beyond these general properties.

Our findings show that orientation coding structure changes along the ventral visual hierarchy. In low-level visual cortex, representational geometry mainly reflected differences between stimulus types, irrespective of which orientations were informative. Moving up the hierarchy, horizontal orientation became increasingly prominent for upright faces only. In FFA, horizontally filtered upright faces stood apart from all other conditions. Accordingly, the Horizontal Upright model explained significant unique variance there, while the Horizontal Inverted and Horizontal Scrambled models did not. Control analyses showed that this increasing prominence was specific to horizontal orientation, since similar models centered on vertical or oblique orientations in upright faces showed no such trend. These findings suggest that orientation coding is transformed along the ventral visual stream to emphasize the orientation content most informative for behavior.

## Results

We used RSA to examine how the principles organizing orientation coding change along the ventral visual hierarchy. We collected 3T fMRI data from 19 subjects viewing upright, inverted, and scrambled versions of orientation-filtered face images (0°–150°, in 30° steps) while performing an orthogonal task (Fig. 1a–c). Our regions of interest spanned the ventral visual hierarchy (Fig. 1d, Supplementary Table 1). They included low-level V1 and V2, mid-level V4 and object-preferring LOC, and high-level face-preferring OFA and FFA. Scene-preferring PPA served as a control region. Comparing representational geometry across upright, inverted, and scrambled face conditions allowed us to test whether behavioral relevance guides how orientation coding changes along the ventral visual hierarchy.

**Figure 1.**
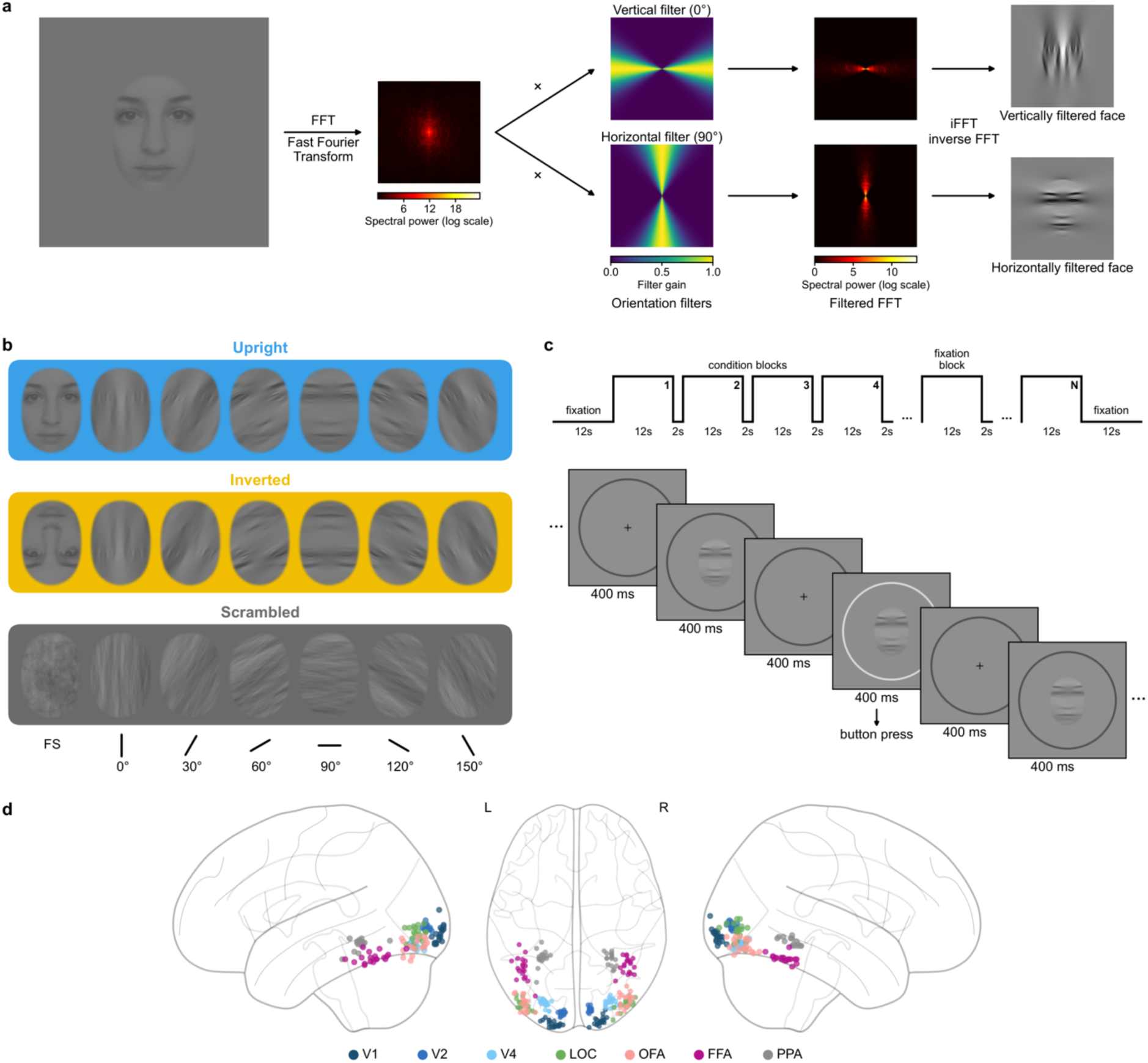
Stimulus generation, fMRI design, and regions of interest. a Face images were filtered in the Fourier domain to isolate specific orientation content. Each image’s Fourier transform was multiplied by a 2D orientation-selective filter, shown here for 0° and 90°. The filter retained energy only within a narrow angular band (SD = 15°) around the target orientation. The result was inverse-transformed to produce an orientation-filtered face. By convention, Fourier-domain orientation is rotated 90° relative to image-space orientation. Filters are named according to the orientation retained in the resulting image. b Example stimulus set. Face images were filtered at 0°, 30°, 60°, 90°, 120°, and 150°, and presented in upright, inverted, or phase-scrambled versions. FS, full-spectrum (unfiltered). c fMRI block design and task. Each run (∼5.5 min) started and ended with 12 s of fixation. Condition blocks (12 s each, 15 trials per block) were separated by 2 s fixation intervals. Within each block, stimuli were presented for 400 ms followed by 400 ms of fixation. All conditions were presented once per run, along with a fixation block used to model the baseline hemodynamic response. The example face in a–c is of one of the authors. In the experiment, each trial in c showed a different identity. d Regions of interest. Each dot marks the median coordinate of one subject’s ROI in one hemisphere, in MNI152NLin2009cAsym space. The ROIs covered low-level V1 and V2, mid-level V4 and object-preferring LOC, high-level face-preferring OFA and FFA, and scene-preferring PPA. All ROIs were defined in each subject’s native space (see Methods).

### Horizontal orientation supports identity recognition only for upright faces

To confirm that horizontal orientation was behaviorally informative in our sample, we tested subjects in a separate identity-recognition task outside the scanner (Fig. 1a). Identity recognition performance followed a bell-shaped tuning profile for upright faces, peaking at horizontal and declining progressively toward vertical (Fig. 2b).

**Figure 2.**
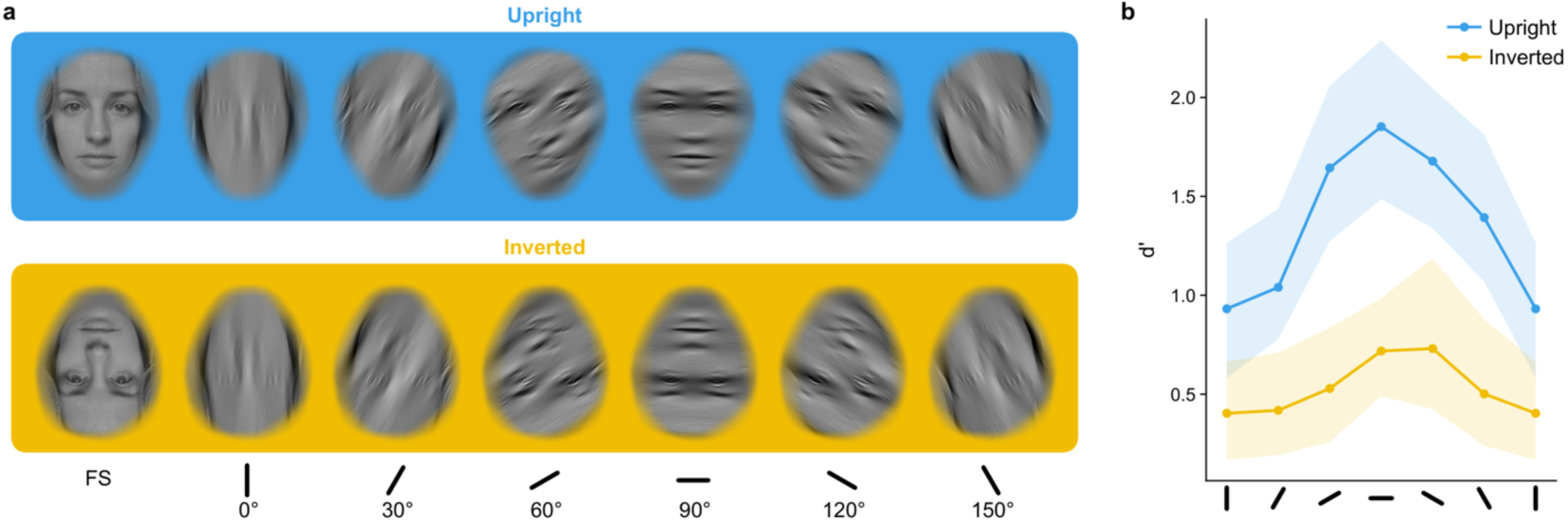
Orientation tuning of face identity recognition behavior. Recognition performance was tested in a separate identity-recognition task outside the scanner. a Example stimuli. Faces were filtered in six orientation bands (0° to 150°, in 30° steps) and shown upright (blue) or inverted (yellow). FS, full-spectrum (unfiltered) face. The example face is of one of the authors. The experiment used images of famous actors (see Methods). b Identity recognition sensitivity (d′) for each orientation band, for upright (blue) and inverted (yellow) faces. Dots show group means and shaded bands show 95% BCa bootstrap confidence intervals across subjects (N = 19). Bar symbols on the x-axis mark each orientation band. The 0° value is repeated at 180° to show the circular orientation axis.

A 2 (stimulus type) × 6 (orientation) repeated-measures ANOVA on sensitivity (d′) showed a significant interaction (*F*(3.55, 63.91) = 2.83, *p* = .037, ηp² = .14, Supplementary Table 2a). The effect of orientation differed between upright and inverted faces. When tested separately by stimulus type, only upright faces showed a significant effect of orientation (*F*(2.82, 50.82) = 8.93, *p* < .001, ηp² = .33, Supplementary Table 2b). For inverted faces, orientation had no significant effect on recognition (*F*(3.52, 63.35) = 2.02, *p* = .111, ηp² = .10).

For upright faces, sensitivity was significantly higher at horizontal than at vertical (0°) and at three of the four oblique bands (30°, 60°, and 150°, one-sided *t*s(18) ≥ 1.97, *p*FDRs ≤ .041, *g*s ≥ 0.43, Supplementary Table 2c). Identity performance at the horizontal band did not differ significantly from performance at the oblique band at 120° (one-sided *t*(18) = 1.19, *p*FDR = .124, *g* = 0.26). Inversion reduced recognition overall (mean d′ = 1.42, 95% CI [1.16, 1.75] for upright vs. 0.55, 95% CI [0.37, 0.84] for inverted faces, *F*(1, 18) = 156.74, *p* < .001, ηp² = .90). This supports past evidence that although upright and inverted faces contain the same horizontal orientation content, this content is behaviorally informative only for upright faces.

### Horizontal content in upright faces organizes geometry in face-preferring regions

To characterize the representational geometry in each ROI, we computed neural representational dissimilarity matrices (RDMs) from crossnobis distances between multivoxel activity patterns per subject and ROI (Fig. 3a). The RDMs contained reliable structure in all ROIs except PPA, whose noise ceiling did not differ from a condition-permuted null (Supplementary Table 3). This likely reflects weak responses to face stimuli in this scene-preferring control region. We therefore show PPA results for completeness but do not interpret them.

**Figure 3.**
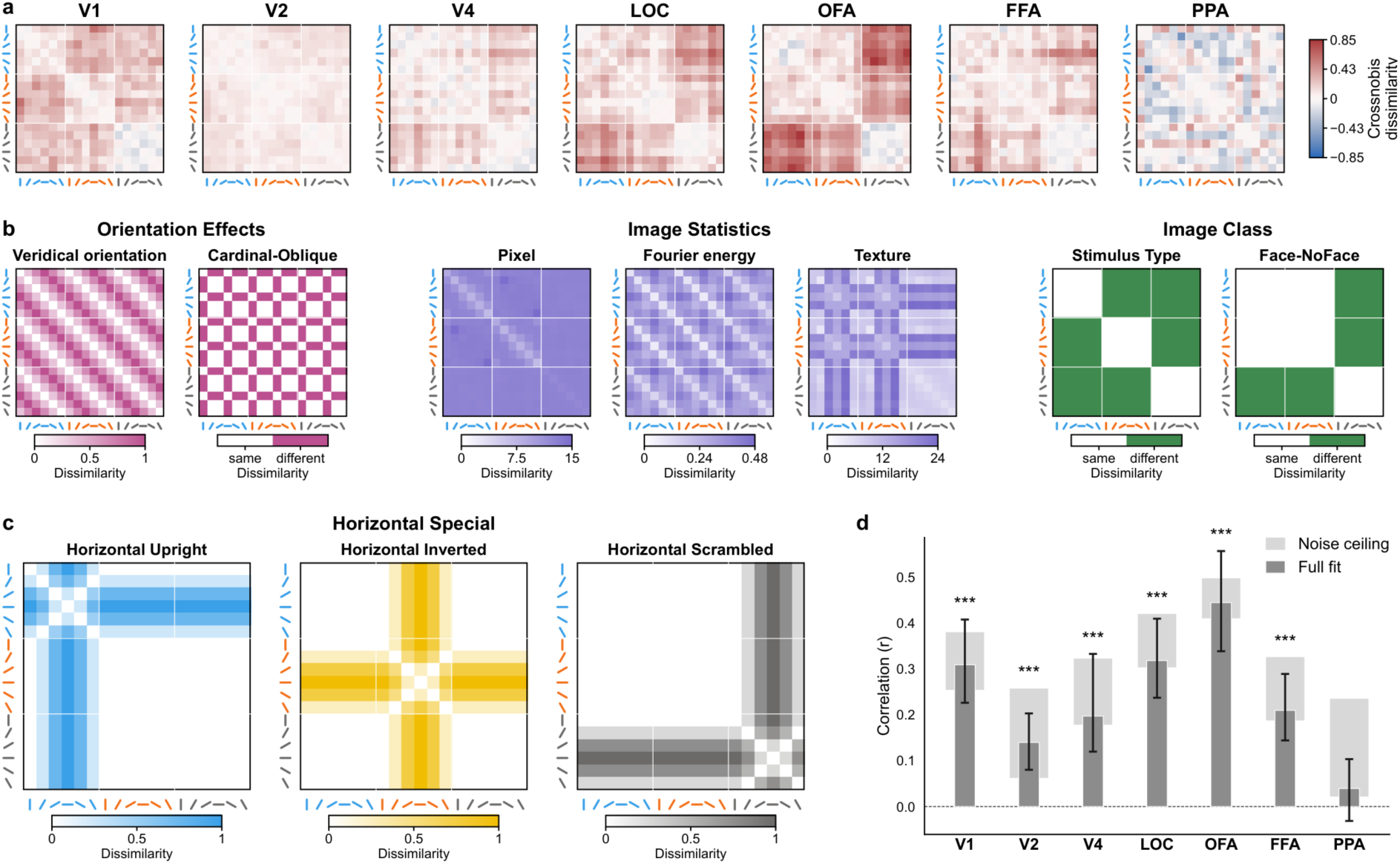
Representational geometry of orientation-filtered faces across the ventral visual hierarchy. a Representational dissimilarity matrices (RDMs) for each ROI, derived by computing crossnobis (cross-validated Mahalanobis) distances between multivoxel activation patterns for each pair of stimulus conditions. Rows and columns represent individual orientations (0°–150°, in 30° steps) grouped by stimulus type: upright (blue), inverted (yellow), and scrambled (gray). Each cell reflects the pairwise dissimilarity between two conditions, with white indicating near-zero dissimilarity, red indicating high dissimilarity, and blue indicating negative values, which may arise from measurement noise when two conditions do not reliably differ. b Model RDMs of the base set, organized into three groups. Orientation Effects models describe differences in orientation itself. Veridical orientation predicts that dissimilarity grows with the angular difference between two orientations, regardless of stimulus type. Cardinal-Oblique predicts that cardinal orientations (0° and 90°) differ from oblique orientations. Image Statistics models describe low- and mid-level image differences (Pixel, Fourier energy, Texture). Image Class models describe differences between stimulus types. Stimulus Type separates upright, inverted, and scrambled faces. Face-NoFace separates intact faces (upright and inverted) from scrambled faces. c Horizontal Special models. Each model predicts that horizontal orientation of one stimulus type is the most distinct from all other conditions, within and across stimulus types. This distinction follows a cos² function centered on horizontal (see Methods). d Full-regression fit in each ROI, compared with the noise ceiling. The full regression includes all models in b and c. Bars show the leave-one-subject-out cross-validated fit as Fisher z-averaged Pearson r across subjects. Error bars show 95% bootstrap confidence intervals. Gray bands show the noise ceiling. Asterisks mark fits significantly above chance (one-sided condition-label permutation test, FDR-corrected across ROIs, * p < .05, ** p < .01, *** p < .001).

To identify which stimulus properties account for the observed neural representational geometry, we compared the neural RDMs with four groups of model RDMs (Fig. 3b, c). In particular, we asked whether neural representations reflect the informativeness of horizontal information, which differs across upright, inverted, and scrambled faces, or more general stimulus properties. Our hypothesis was tested with three Horizontal Special models (Fig. 3c). Each model predicted that horizontally filtered images of one stimulus type would be distinct from all other conditions. In each model, conditions of the target stimulus type were weighted by how close their orientation was to horizontal, following a cos² function (see Methods). Conditions of the other two stimulus types received zero weight, so the horizontal condition of the target stimulus type stood apart in the model. Only the Horizontal Upright model reflected our hypothesis, while the Horizontal Inverted and Horizontal Scrambled models served as controls. Three additional model groups captured more general stimulus differences, namely generic orientation coding (Orientation Effects), low- and mid-level visual features (Image Statistics), and stimulus category (Image Class). Together, these three groups formed the base models (Fig. 3b), against which we tested the Horizontal Special models.

To estimate the contribution of each model along the hierarchy, we fit all ten models together in a ridge regression. The full regression fit the neural geometry significantly in V1, V2, V4, LOC, OFA, and FFA (leave-one-subject-out cross-validation, pFDR ≤ .001, condition-label permutation test, Fig. 3d, Supplementary Table 4). Since some models were correlated with each other (Supplementary Fig. 1), we computed the unique variance explained by each model (unique R²), i.e. only the variance a model explains beyond all others. This was computed in-sample, as the drop in R² when that model was removed from the full regression (see Methods).

None of the Orientation Effects models explained significant unique variance in any ROI (unique R² = .001–.004, all pFDRs ≥ .586, Fig. 4, Supplementary Table 5). These findings suggest that orientation angle alone was insufficient to account for the observed neural geometry. The neural geometry in V1 instead depended on stimulus type, with smaller distances among orientations within a stimulus type than between stimulus types (Mdiff [between − within] = .20, 95% CI [.14, .27], *t*(18) = 6.05, *p*FDR < .001, *g* = 1.33, Supplementary Table 6). This pattern also held in V2, V4, LOC, OFA, and FFA. The Orientation Effects models predicted the same distance between orientations whether these came from the same or from different stimulus types and thus did not capture this structure.

**Figure 4.**
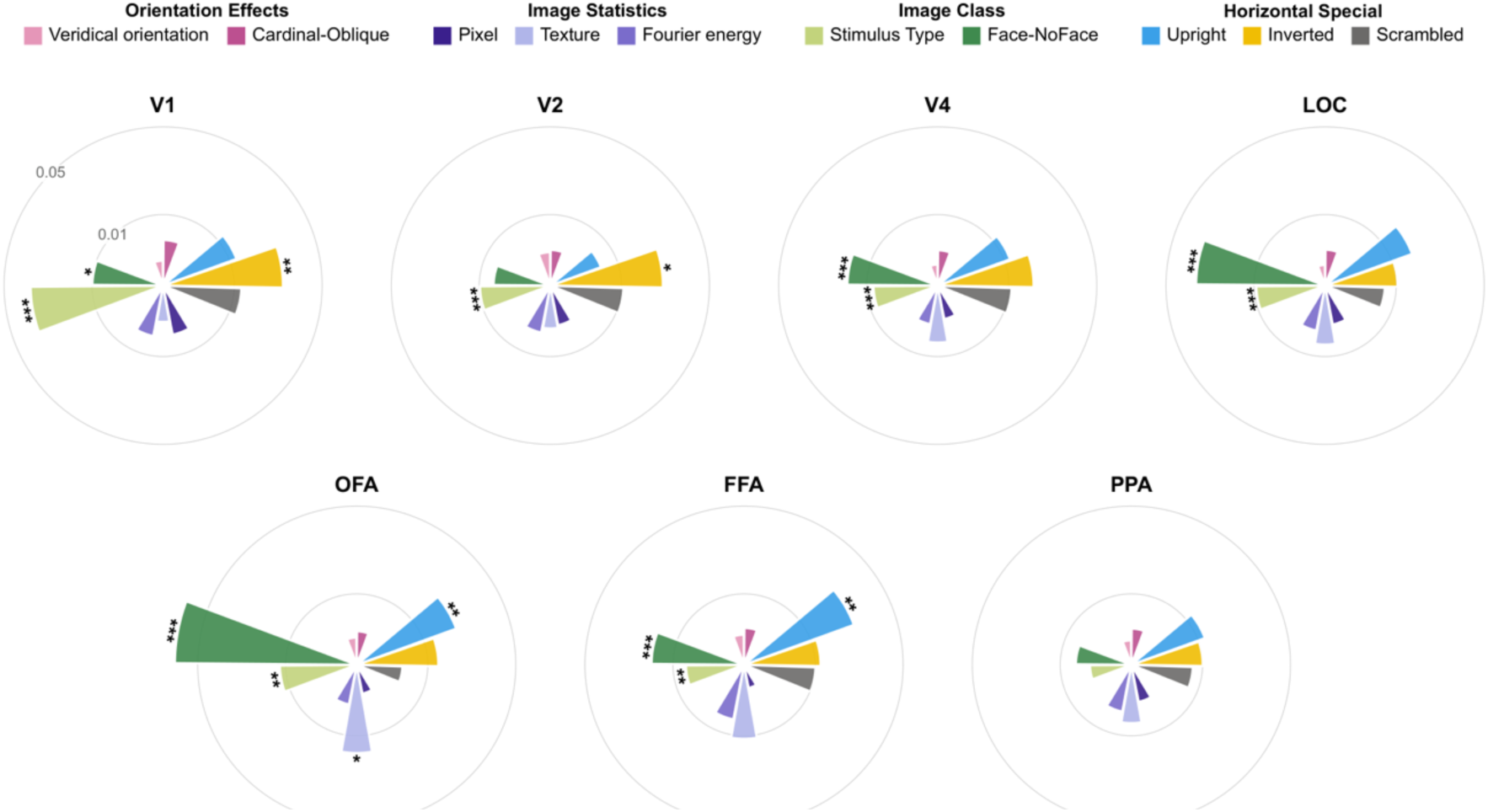
Unique variance explained by each model. Wedges show the ten models, grouped by direction: Orientation Effects (top), Horizontal Special (right), Image Statistics (bottom), and Image Class (left). Wedge area is proportional to mean unique R², i.e., the drop in R² when that model is removed from the full regression. All plots share one scale, so wedge areas can be compared across models and across ROIs. Rings (labeled in V1) mark unique R² = .01 and .05. Asterisks mark unique R² significantly different from chance (*pFDR < .05, **pFDR < .01, ***pFDR < .001; condition-label permutation test, BH-FDR-corrected across ROIs and models). See Supplementary Table 5 for statistics.

The Image Statistics models also captured little of the separation between stimulus types (Fig. 3b). The Pixel model predicted similarly large distances across all condition pairs, with no clear stimulus type structure. The Fourier energy model did not strongly distinguish between the three stimulus types, since all stimuli were filtered identically. Only the Texture model showed partial separation between stimulus types, distinguishing scrambled images from faces. Accordingly, the only significant Image Statistics effect was for the Texture model in OFA, where neural geometry strongly separated faces from scrambled images (unique R² = .015, 95% CI [.010, .023], *p*FDR = .014, *g* = 0.55, Fig. 4, Supplementary Table 5).

In contrast, the Image Class models, which captured categorical differences between stimulus types, explained significant unique variance in most ROIs (unique R² = .007–.065, all pFDRs ≤ .036, Fig. 4, Supplementary Table 5). Along the hierarchy, the observed geometry shifted from separating all three stimulus types in V1 to separating faces from scrambled images in V4, LOC, OFA, and FFA (Fig. 3a). Accordingly, the Stimulus Type model explained more unique variance than the Face-NoFace model in V1 (unique R² difference, Stimulus Type − Face-NoFace = .025, 95% CI [.010, .045], pFDR < .001, g = 0.65, Fig. 4, Supplementary Table 7). In V2, the two models did not differ significantly (unique R² difference, Stimulus Type − Face-NoFace = .003, 95% CI [−.002, .012], pFDR = .216, g = 0.37). In higher visual regions, the Face-NoFace model instead explained more unique variance (unique R² difference, Face-NoFace − Stimulus Type = .008 to .054, all pFDRs ≤ .010, Supplementary Table 7), with the largest difference observed in OFA (unique R² difference, Face-NoFace − Stimulus Type = .054, 95% CI [.028, .088], pFDR < .001, g = 0.71). Thus, the neural geometry separated stimulus types at every level of the hierarchy.

Beyond all other models, the Horizontal Upright model explained significant unique variance in face-preferring OFA and FFA (unique R² = .022–.027, both pFDRs = .008, g = 0.31–0.36, Fig. 4, Supplementary Table 5). Neither the Horizontal Inverted nor the Horizontal Scrambled model explained significant unique variance in these regions (unique R² = .004–.013, all pFDRs ≥ .332). In OFA, the Horizontal Upright model explained more unique variance than the Horizontal Scrambled model (unique R² difference = .018, 95% CI [.005, .043], pFDR = .004, g = 0.42), but not more than the Horizontal Inverted model (pFDR = .077). In FFA, it explained more unique variance than both Horizontal Inverted (unique R² difference = .015, 95% CI [.001, .041], pFDR = .028, g = 0.33) and Horizontal Scrambled models (unique R² difference = .017, 95% CI [.003, .042], pFDR = .020, g = 0.37, Supplementary Table 8). Horizontal content in upright faces thus organized neural geometry in OFA and FFA, beyond generic orientation, image statistics, and image class.

In contrast, the Horizontal Inverted model explained significant unique variance only in low-level V1 and V2 (unique R² = .025–.028, pFDRs ≤ .015, g = 0.32–0.37, Fig. 4, Supplementary Table 5). In both regions, it explained more unique variance than the Horizontal Upright (unique R² differences = .016–.019, pFDRs ≤ .029) and Horizontal Scrambled models (unique R² differences = .014–.016, pFDRs ≤ .030, Supplementary Table 8). The Horizontal Scrambled model explained no significant unique variance in any ROI (unique R² = .004–.012, all pFDRs ≥ .586).

### Horizontal content in upright faces becomes increasingly prominent along the ventral visual hierarchy

We next asked how the prominence of horizontal content in upright faces changed along the hierarchy. Unique variance may underestimate model contributions, because it reflects only what a model captures beyond all other models. In effect, each Horizontal Special model competed not only with the base models, but also with the other two Horizontal Special models. We therefore ran a second, incremental analysis, in which each Horizontal Special model was added separately to the base models (Orientation Effects, Image Statistics, and Image Class). The resulting incremental variance (ΔR², in-sample) measured what each model added beyond the base models in each region, without competition from the other two. A larger ΔR² indicated that horizontal content of the target stimulus type was more prominent in the neural geometry.

In low-level V1 and V2, only the Horizontal Inverted model added significant incremental variance (Δ*R*² = .023–.027, *p*FDRs ≤ .048, Fig. 5a, Supplementary Table 9), while Horizontal Upright and Horizontal Scrambled models did not (*p*FDRs ≥ .698). The Horizontal Inverted model added significantly more variance than the Horizontal Upright model (Δ*R*² difference = .016–.017, *p*FDRs ≤ .044, Table 1), but not more than the Horizontal Scrambled model (ΔR² difference = .012–.015, pFDRs ≥ .051).

**Figure 5.**
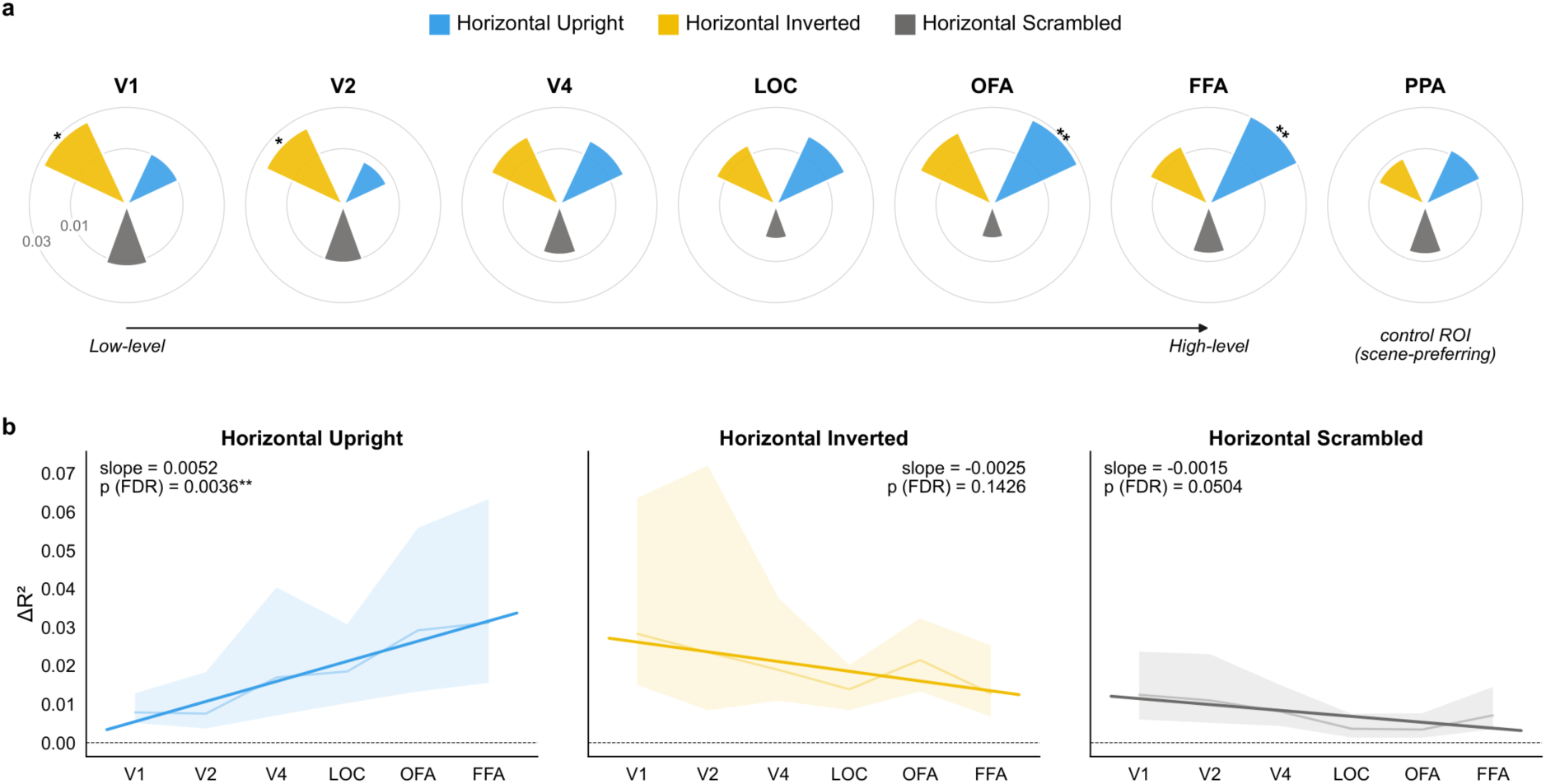
Incremental variance (ΔR²) explained by the Horizontal Special models along the ventral visual hierarchy. a Incremental variance explained by each Horizontal Special model in each ROI. Each model was added to the base models separately. Wedge area is proportional to mean ΔR² over the base models across subjects. All plots share one scale. Rings (labeled in V1) mark ΔR² = .01 and .03. Asterisks mark ΔR² significantly different from chance (*pFDR < .05, **pFDR < .01, ***pFDR < .001; condition-label permutation test, FDR-corrected across all 21 ROI × model tests). b Change in ΔR² across the hierarchy for each Horizontal Special model. Slopes of ΔR² against hierarchy position (V1 to FFA) were fit for each subject (n = 18). Thin lines show mean ΔR² in each ROI, and shaded bands show 95% bootstrap confidence intervals across subjects. Straight lines show the mean of per-subject fits. Asterisks mark slopes significantly different from chance (ROI-order permutation test, FDR-corrected across the three models, levels as in a). PPA is excluded from the fit.

**Table 1.** Pairwise comparisons of incremental variance (ΔR²) between Horizontal Special models in each ROI. ΔR² is the variance each model adds to the base models (Orientation Effects, Image Statistics, and Image Class). For each ROI, we tested whether ΔR² differed between Horizontal Special model pairs using a two-sided condition-label permutation test. pFDR is the corrected p value (Benjamini–Hochberg, across all ROI × model-pair comparisons); 95% CI is the bootstrapped (BCa) confidence interval on the mean difference; g is Hedges’ g computed against the permutation null.

| ROI | Model 1 | Model 2 | N | Mdiff (Model 1 − Model 2) | 95% CI | pFDR (Model 1 ≠ Model 2) | Hedges' g |
|---|---|---|---|---|---|---|---|
| V1 | Horizontal Upright | Horizontal Inverted | 19 | −.017 | [−.049, −.002] | .044 | −0.33 |
|  |  | Horizontal Scrambled |  | −.002 | [−.012, .008] | .811 | −0.07 |
|  | Horizontal Inverted | Horizontal Scrambled |  | .015 | [−.0002, .044] | .057 | 0.31 |
| V2 | Horizontal Upright | Horizontal Inverted | 19 | −.016 | [−.050, −.004] | .038 | −0.35 |
|  |  | Horizontal Scrambled |  | −.003 | [−.012, .005] | .600 | −0.16 |
|  | Horizontal Inverted | Horizontal Scrambled |  | .012 | [−.005, .054] | .051 | 0.21 |
| V4 | Horizontal Upright | Horizontal Inverted | 19 | −.002 | [−.011, .007] | .766 | −0.10 |
|  |  | Horizontal Scrambled |  | .008 | [−.002, .032] | .209 | 0.23 |
|  | Horizontal Inverted | Horizontal Scrambled |  | .010 | [.001, .029] | .130 | 0.35 |
| LOC | Horizontal Upright | Horizontal Inverted | 18 | .005 | [−.004, .014] | .554 | 0.22 |
|  |  | Horizontal Scrambled |  | .015 | [.007, .028] | .044 | 0.63 |
|  | Horizontal Inverted | Horizontal Scrambled |  | .010 | [.004, .017] | .135 | 0.65 |
| OFA | Horizontal Upright | Horizontal Inverted | 19 | .008 | [−.008, .029] | .190 | 0.19 |
|  |  | Horizontal Scrambled |  | .025 | [.009, .052] | .001 | 0.52 |
|  | Horizontal Inverted | Horizontal Scrambled |  | .017 | [.009, .026] | .006 | 0.82 |
| FFA | Horizontal Upright | Horizontal Inverted | 19 | .017 | [.005, .043] | .031 | 0.41 |
|  |  | Horizontal Scrambled |  | .023 | [.010, .051] | .001 | 0.53 |
|  | Horizontal Inverted | Horizontal Scrambled |  | .006 | [−.002, .015] | .365 | 0.29 |
| PPA | Horizontal Upright | Horizontal Inverted | 17 | .003 | [−.004, .013] | .632 | 0.17 |
|  |  | Horizontal Scrambled |  | .004 | [−.003, .011] | .583 | 0.25 |
|  | Horizontal Inverted | Horizontal Scrambled |  | .001 | [−.010, .006] | .874 | 0.04 |

In mid-level V4 and LOC, the advantage of the Horizontal Inverted model disappeared. No Horizontal Special model added significant incremental variance in either region (pFDRs ≥ .159, Supplementary Table 9). In V4, the three models also did not differ from each other (pFDRs ≥ .130, Table 1). In LOC, the Horizontal Upright model added significantly more variance than the Horizontal Scrambled model (ΔR² difference = .015, 95% CI [.007, .028], pFDR = .044, Table 1), but not more than the Horizontal Inverted model (ΔR² difference = .005, 95% CI [−.004, .014], pFDR = .554).

In face-preferring OFA and FFA, only the Horizontal Upright model added significant incremental variance (ΔR² = .028–.031, both pFDRs = .002, Supplementary Table 9). The Horizontal Inverted and Horizontal Scrambled models were not significant in either region (pFDRs ≥ .052). In OFA, both the Horizontal Upright and Horizontal Inverted models added significantly more variance than the Horizontal Scrambled model (ΔR² differences = .017–.025, pFDRs ≤ .006, Table 1). The Horizontal Upright and Horizontal Inverted models did not differ significantly (ΔR² difference = .008, 95% CI [−.008, .029], pFDR = .190). In FFA, the Horizontal Upright model added significantly more variance than both the Horizontal Inverted (ΔR² difference = .017, 95% CI [.005, .043], pFDR = .031) and Horizontal Scrambled models (ΔR² difference = .023, 95% CI [.010, .051], pFDR = .001, Table 1).

Because face processing is right-lateralized^32–34^, we tested whether the incremental variance added by Horizontal Special models in OFA and FFA differed between hemispheres (Supplementary Fig. 2). The Horizontal Upright model added significant incremental variance only in right OFA and right FFA (ΔR² = .027–.033, pFDRs ≤ .010, Supplementary Table 10a). Still, ΔR² did not differ significantly between hemispheres for any model after FDR correction (pFDRs ≥ .117, Supplementary Table 10b).

To characterize how each Horizontal Special model’s contribution changed across the hierarchy, we fit the slope of ΔR² from V1 to FFA for each subject and model (n = 18; see Methods). The Horizontal Upright model showed a significant positive slope (slope = 0.0052, 95% CI [0.0022, 0.0101], pFDR = .004, g = 0.60, Fig. 5b, Supplementary Table 11). This slope was significantly steeper than those of the Horizontal Inverted (slope difference = 0.0078, 95% CI [0.0036, 0.0146], pFDR < .001, g = 0.64, Table 2) and Horizontal Scrambled models (slope difference = 0.0068, 95% CI [0.0035, 0.0110], pFDR < .001, g = 0.77). In contrast, neither the Horizontal Inverted nor the Horizontal Scrambled model showed a significant increase (slope = −0.0025, 95% CI [−0.0113, 0.0008], pFDR = .143, g = −0.22; slope = −0.0015, 95% CI [−0.0036, 0.0000], pFDR = .0504, g = −0.37, respectively). Their slopes also did not differ significantly from each other (slope difference = −0.0010, 95% CI [−0.0081, 0.0031], pFDR = .588, g = −0.08, Table 2). Horizontal orientation thus became increasingly prominent from V1 to FFA for upright faces only. Neural geometry therefore increasingly aligned with what is informative for behavior.

**Table 2.** Pairwise comparisons of ΔR² slopes across the ventral visual system between Horizontal Special models. Slopes were fit for each subject and model from V1 to FFA (see Methods). Slope differences between models were tested with a two-sided permutation test. pFDR is the corrected p value (Benjamini–Hochberg); 95% CI is the bootstrapped (BCa) confidence interval on the mean difference; g is Hedges’ g.

| Model 1 | Model 2 | N | Δ slope (Model 1 − Model 2) | 95% CI | pFDR (Model 1 ≠ Model 2) | Hedges' g |
|---|---|---|---|---|---|---|
| Horizontal Upright | Horizontal Inverted | 18 | 0.0078 | [0.0036, 0.0146] | <.001 | 0.64 |
|  | Horizontal Scrambled |  | 0.0068 | [0.0035, 0.0110] | <.001 | 0.77 |
| Horizontal Inverted | Horizontal Scrambled |  | −0.0010 | [−0.0081, 0.0031] | .588 | −0.08 |

### No other orientation in upright faces increases in prominence along the hierarchy

The Horizontal Upright model varies only across upright conditions and treats all inverted and scrambled conditions alike. Part of its fit could therefore reflect a general separation of upright faces from the other stimulus types, rather than the behavioral informativeness of horizontal orientation. To test whether its increase along the hierarchy was specific to horizontal orientation, we repeated the incremental analysis with three control models for upright faces. We built the control models in the same way as the Horizontal Upright model, centering one on vertical (Vertical Upright, 0°) and two on obliques (Oblique45 Upright, 45°, and Oblique135 Upright, 135°; Fig. 6a). The oblique controls were centered halfway between the cardinals to avoid overlap with the horizontal and vertical models (see Methods). Like the Horizontal Upright model, these control models separated upright faces from the other stimulus types but emphasized a different orientation. If neural geometry follows behavioral informativeness, only horizontal orientation in upright faces should become increasingly prominent along the hierarchy. The control models should then neither add significant variance in face-preferring regions nor show increasing variance from V1 to FFA.

**Figure 6.**
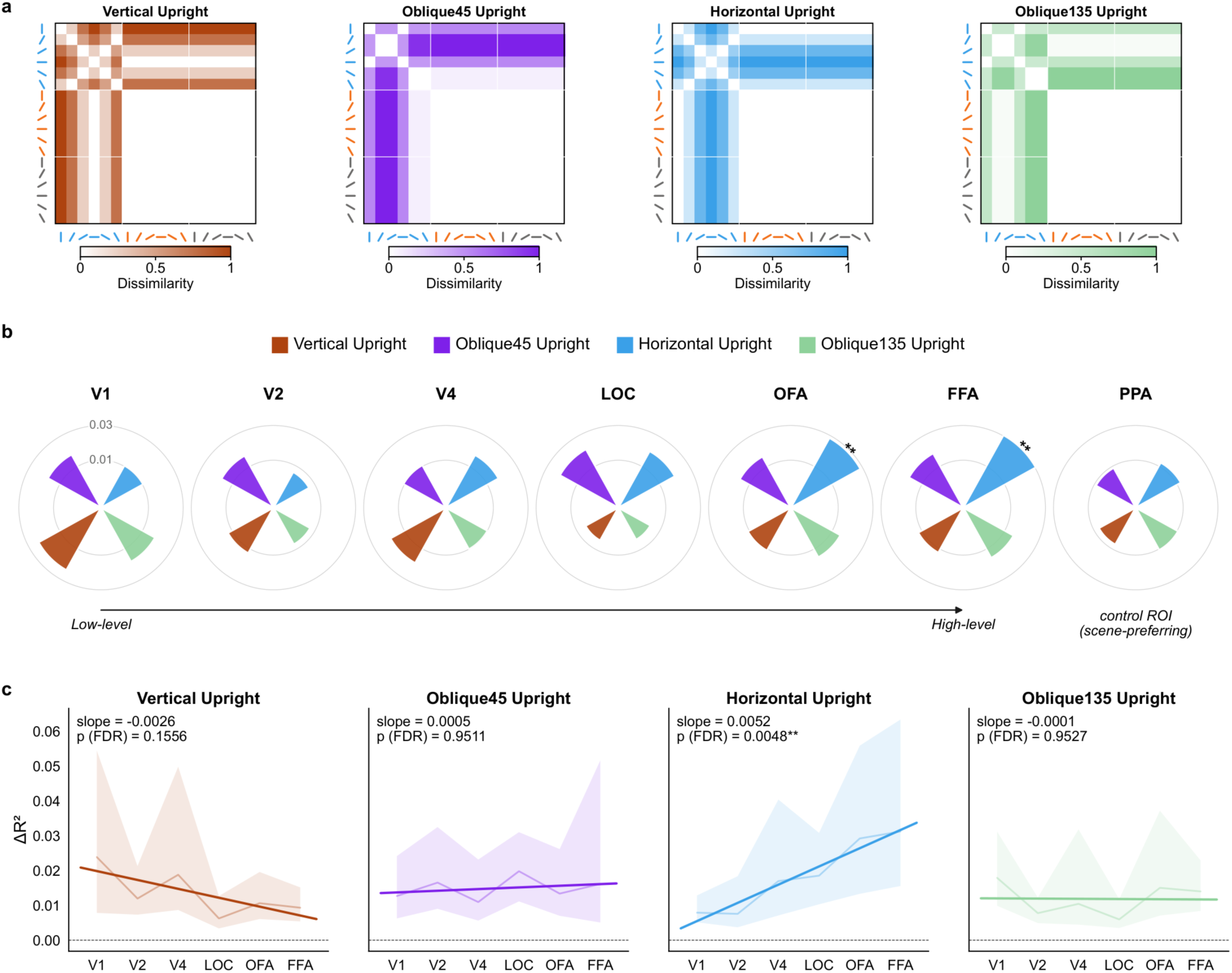
The increase in ΔR² along the hierarchy is specific to horizontal orientation in upright faces. a Upright orientation models. Horizontal Upright (Fig. 5) and three control models built with the same separation between upright faces and other stimulus types but centered either on vertical (Vertical Upright, 0°), or the two oblique orientations (Oblique45 Upright, 45°; Oblique135 Upright, 135°). All four apply to upright faces only. b Incremental variance explained by each upright orientation model in each ROI. Each model was added to the base models separately. Wedge area is proportional to mean ΔR² over the base models across subjects. All plots share one scale. Rings (labeled in V1) mark ΔR² = .01 and .03. Asterisks mark ΔR² significantly different from chance (*pFDR < .05, **pFDR < .01, ***pFDR < .001; condition-label permutation test, FDR-corrected across all 28 ROI × model tests). c Change in ΔR² across the hierarchy for each upright orientation model. Slopes of ΔR² against hierarchy position (V1 to FFA) were fit for each subject (n = 18). Thin lines show mean ΔR² in each ROI, and shaded bands show 95% bootstrap confidence intervals across subjects. Straight lines show the mean of the per-subject fits. Asterisks mark slopes significantly different from chance (ROI-order permutation test, FDR-corrected across the four models, levels as in b). PPA is excluded from the fit.

In OFA and FFA, only the Horizontal Upright model added significant incremental variance (ΔR² = .028–.031, *p*FDRs = .003; Fig. 6b), while none of the three control models did (*p*FDRs ≥ .204, Supplementary Table 12). In both regions, the Horizontal Upright model added more variance than all three control models (ΔR² differences = .013–.019, *p*FDRs ≤ .038, Table 3). The effect thus depended on horizontal orientation, not on separating upright faces from other stimulus types. As in the previous analysis, the Horizontal Upright model added significant incremental variance only in the right hemisphere in both regions (ΔR² = .027–.033, pFDRs ≤ .013, Supplementary Table 13a). Its ΔR² did not differ significantly between hemispheres after FDR correction (pFDRs ≥ .155, Supplementary Fig. 3, Supplementary Table 13b). The control models added no significant incremental variance in either hemisphere (pFDRs ≥ .292).

**Table 3.** Pairwise comparisons of incremental variance (ΔR²) between Horizontal Upright and the upright control models in each ROI. ΔR² is the variance each model adds to the base models (Orientation Effects, Image Statistics, and Image Class). The control models were centered either on vertical (Vertical Upright) or on one of the two obliques (Oblique45 Upright, Oblique135 Upright). For each ROI, we tested whether ΔR² differed between Horizontal Upright and each control model using a two-sided condition-label permutation test. pFDR is the corrected p value (Benjamini–Hochberg, across all ROI × model-pair comparisons); 95% CI is the bootstrapped (BCa) confidence interval on the mean difference; g is Hedges’ g computed against the permutation null.

| ROI | Model 1 | Model 2 | N | Mdiff (Model 1 − Model 2) | 95% CI | pFDR (Model 1 ≠ Model 2) | Hedges' g |
|---|---|---|---|---|---|---|---|
| V1 | Horizontal Upright | Vertical Upright | 19 | −.012 | [−.042, .005] | .119 | −0.24 |
|  |  | Oblique45 Upright |  | −.006 | [−.016, .002] | .373 | −0.29 |
|  |  | Oblique135 Upright |  | −.007 | [−.020, .005] | .363 | −0.23 |
| V2 | Horizontal Upright | Vertical Upright | 19 | −.005 | [−.012, .003] | .428 | −0.26 |
|  |  | Oblique45 Upright |  | −.008 | [−.023, −.002] | .129 | −0.38 |
|  |  | Oblique135 Upright |  | −.0005 | [−.005, .006] | .909 | −0.04 |
| V4 | Horizontal Upright | Vertical Upright | 19 | −.002 | [−.027, .016] | .832 | −0.03 |
|  |  | Oblique45 Upright |  | .006 | [−.006, .026] | .373 | 0.16 |
|  |  | Oblique135 Upright |  | .006 | [.001, .015] | .373 | 0.38 |
| LOC | Horizontal Upright | Vertical Upright | 18 | .012 | [.002, .025] | .099 | 0.46 |
|  |  | Oblique45 Upright |  | −.001 | [−.011, .012] | .832 | −0.05 |
|  |  | Oblique135 Upright |  | .013 | [.004, .022] | .051 | 0.61 |
| OFA | Horizontal Upright | Vertical Upright | 19 | .018 | [.002, .045] | .020 | 0.35 |
|  |  | Oblique45 Upright |  | .013 | [−.001, .040] | .024 | 0.29 |
|  |  | Oblique135 Upright |  | .014 | [.004, .031] | .020 | 0.45 |
| FFA | Horizontal Upright | Vertical Upright | 19 | .019 | [.001, .052] | .020 | 0.34 |
|  |  | Oblique45 Upright |  | .013 | [−.011, .036] | .038 | 0.24 |
|  |  | Oblique135 Upright |  | .016 | [.002, .045] | .020 | 0.35 |
| PPA | Horizontal Upright | Vertical Upright | 17 | .004 | [−.002, .013] | .644 | 0.25 |
|  |  | Oblique45 Upright |  | .003 | [−.003, .008] | .732 | 0.21 |
|  |  | Oblique135 Upright |  | .001 | [−.010, .011] | .832 | 0.06 |

We then repeated the hierarchy slope analysis from the previous section, now comparing the Horizontal Upright model with the three control models. Only the Horizontal Upright model showed a significant positive slope (slope = 0.0052, 95% CI [0.0022, 0.0100], pFDR = .005, g = 0.60, Fig. 6c, Supplementary Table 14). This slope was significantly steeper than those of all three control models (slope differences = 0.0048–0.0078, pFDRs ≤ .012, gs ≥ 0.42, Table 4). The slopes for the Vertical Upright, Oblique45 Upright, and Oblique135 Upright models did not differ significantly from zero (slopes = −0.0026 to 0.0005, pFDRs ≥ .156, Supplementary Table 14).

**Table 4.** Pairwise comparisons of ΔR² slopes across the ventral visual system between Horizontal Upright and the upright control models. The control models were centered either on vertical (Vertical Upright) or on one of the two obliques (Oblique45 Upright, Oblique135 Upright). Slopes were fit for each subject and model from V1 to FFA (see Methods). Slope differences between Horizontal Upright and each control model were tested with a two-sided permutation test. pFDR is the corrected p value (Benjamini–Hochberg); 95% CI is the bootstrapped (BCa) confidence interval on the mean difference; g is Hedges’ g.

| Model 1 | Model 2 | N | Δ slope (Model 1 − Model 2) | 95% CI | pFDR (Model 1 ≠ Model 2) | Hedges' g |
|---|---|---|---|---|---|---|
| Horizontal Upright | Vertical Upright | 18 | 0.0078 | [0.0031, 0.0164] | <.001 | 0.54 |
|  | Oblique45 Upright |  | 0.0048 | [0.0004, 0.0102] | .012 | 0.42 |
|  | Oblique135 Upright |  | 0.0053 | [0.0025, 0.0102] | <.001 | 0.64 |

These results held under two alternative control choices. First, because no stimuli were filtered at 45° or 135°, we also tested controls centered on each stimulus orientation (Supplementary Fig. 4, Supplementary Table 15). The Horizontal Upright model was again the only model to add significant incremental variance in OFA and FFA (both pFDRs = .004, all other models pFDRs ≥ .101). In OFA, it explained more variance than the control models centered on 0°, 30°, and 150° (pFDRs ≤ .020). In FFA, it explained more variance than those centered on 0° and 150° (pFDRs ≤ .025), but not the one centered on 30° (pFDR = .057). In neither region did it differ significantly from the controls centered on 60° and 120° (pFDRs ≥ .068), which overlap strongly with the Horizontal Upright model (r = .69). The Horizontal Upright model again had the only significant positive slope along the hierarchy (pFDR = .006, all other models pFDRs ≥ .122). This slope was steeper than those of all five filter-orientation controls (slope differences = 0.0028–0.0078, pFDRs ≤ .048).

Second, with cos² tuning, models centered on orthogonal orientations predict identical dissimilarities within a stimulus type (see Methods). The Horizontal Upright and Vertical Upright models thus produced the same upright–upright RDM block, as did Oblique45 Upright and Oblique135 Upright (Fig. 6a). We therefore repeated the analysis with a narrower cos⁴ tuning function, which breaks this symmetry (Supplementary Fig. 5a). Each model then also predicts distinct dissimilarities among upright faces. The Horizontal Upright model was again the only model that added significant variance, and only in OFA and FFA (pFDRs = .015, all other models and ROIs pFDRs ≥ .288, Supplementary Fig. 5b; Supplementary Table 16a). In these regions, it again explained more variance than all three control models (ΔR² differences = .015–.021, pFDRs ≤ .0497, Supplementary Table 16b). Only the Horizontal Upright model showed a significant positive slope along the hierarchy (slope = 0.0058, pFDR = .004, control models pFDRs ≥ .198, Supplementary Fig. 5c; Supplementary Table 16c), and its slope was steeper than those of all three control models (slope differences = 0.0058–0.0085, pFDRs ≤ .006, Supplementary Table 16d).

We ran the same control analysis for inverted and scrambled faces. For each stimulus type, we compared the horizontal model with three control models of that same stimulus type, centered on vertical, 45°, and 135° (Supplementary Fig. 6, Supplementary Table 17). Although the Horizontal Inverted model had added more incremental variance than the Horizontal Upright model in V1 and V2 (Fig. 5a), it did not add more variance than the inverted control models in any ROI (pFDRs ≥ .154). The Horizontal Inverted effect in V1 and V2 was therefore not specific to horizontal orientation. The Horizontal Scrambled model also did not add more variance than the scrambled control models (pFDRs ≥ .091). No inverted or scrambled model showed a significant slope along the hierarchy (pFDRs ≥ .158).

Together, these results show that the ventral visual hierarchy increasingly emphasized horizontal orientation in upright faces, the orientation most informative for behavior.

## Discussion

Orientation is usually treated as a low-level feature coded in the primary visual cortex. Yet it is also retained in higher visual areas^11^. These areas show enhanced responses to specific orientations, such as cardinal orientations in scene-preferring regions and horizontal orientation in face-preferring regions^12–14^. How orientation coding changes between these stages to support high-level perception has remained unclear. Our results show a transformation of orientation coding along the ventral visual hierarchy, in which behaviorally informative orientations become increasingly prominent. Using orientation-filtered upright, inverted, and scrambled faces, we found that horizontal orientation becomes increasingly prominent in the representational geometry from low- to high-level visual regions. This increase occurred only for upright faces, in which horizontal cues are most informative for identity recognition. Inverted and scrambled faces had the same orientation content but showed no such effect. Low-level features may thus gain representational prominence along the ventral visual hierarchy only when they are behaviorally informative.

We used horizontal tuning for face recognition as a measure of behavioral informativeness. Horizontal orientation is well established as the most informative orientation for recognizing upright faces^15,16,24,25,35,36^. We replicated this advantage in our subjects, who performed an identity recognition task outside the scanner (Fig. 2). Horizontal orientation was less informative for recognizing inverted faces, in line with the notion that horizontal dependence is driven by visual mechanisms specialized for the processing of the upright face^25,36^. The fMRI experiment also included scrambled faces, orientation-filtered in the same way. Scrambled faces carry no coherent identity, so their horizontal content has no behavioral information to convey. We reasoned that if orientation coding follows behavioral informativeness, horizontal orientation would become increasingly prominent along the hierarchy for upright faces, but not for inverted or scrambled faces.

To test this prediction, we examined the representational geometry of each region, from V1 to FFA. We first controlled for general stimulus and image properties with three groups of base models, describing generic orientation coding, low- and mid-level image statistics, and categorical distinctions between stimulus types. Generic orientation models explained little of the neural geometry, even in V1 and V2. These models treat orientation mainly as an angle, as is typical in studies using narrowband gratings. In natural images, orientation content is instead tied to image structure, such as the edges and contours of objects. Our filtered faces preserve this link, as each band retains part of the facial structure. Inversion and scrambling change this structure. Inversion flips facial features in the picture plane, and scrambling disrupts them. Both manipulations alter the spatial arrangement of the facial features while preserving overall orientation content. Image Statistics models could in principle capture such differences. Yet, Pixel and Fourier energy models explained little, and Texture explained reliable unique variance only in OFA, in line with reports that texture statistics account for part of ventral visual responses^37,38^. Instead, Image Class models consistently captured more of the neural geometry, explaining significant unique variance in V1, V2, V4, LOC, OFA, and FFA. Stimulus Type explained more variance in V1, while Face-NoFace, which separates intact from scrambled faces, explained more in V4, LOC, OFA, and FFA. Even low-level areas thus grouped these images mainly by their overall structure, not by orientation or image statistics.

Beyond these differences in overall structure, a region representing orientation by its behavioral informativeness should set horizontally filtered upright faces apart from all other conditions. The Horizontal Upright model captured this prediction (Fig. 3c). The Horizontal Inverted and Horizontal Scrambled models served as controls, making the same prediction for inverted and scrambled faces, in which horizontal orientation gives no behavioral advantage. Matching this prediction, the Horizontal Upright model explained significant unique variance beyond all other models in the face-preferring OFA and FFA, while the control models did not (Fig. 4). In OFA, the Horizontal Upright model explained more unique variance than the Horizontal Scrambled model, but not more than the Horizontal Inverted model. OFA is thought to represent face features more locally and its response is overall less affected by face inversion than FFA^27,39^. In upright and inverted faces, the horizontal band still carries critical face features, such as the eyes, brows, and mouth. OFA may therefore not distinguish horizontal content between upright and inverted faces. In FFA, by contrast, the Horizontal Upright model exceeded both Horizontal Inverted and Horizontal Scrambled models. The FFA geometry was thus organized around horizontal content only for upright faces, where face features appear in their typical arrangement. Unlike OFA, FFA responds to both face features and their configuration^39^, and its response is strongly reduced by inversion^27^. FFA may therefore emphasize horizontal content only when this configuration is intact. This prominence of horizontal content for upright faces increased along the visual hierarchy. When each Horizontal Special model was added to the base models, only the Horizontal Upright model showed increasing incremental variance (ΔR²) from low- to high-level regions, while the control models showed no such increase (Fig. 5b).

As face-preferring areas respond more strongly to upright than to inverted faces^27,40,41^, the Horizontal Upright result could partly reflect a general separation of upright faces from inverted and scrambled faces, in addition to the informativeness of horizontal orientation. The base models already accounted for this separation through the Stimulus Type model. To rule out any remaining structure specific to upright faces, we compared the Horizontal Upright model with three control models (Fig. 6a). The Vertical, Oblique45, and Oblique135 Upright models kept the same separation of upright from inverted and scrambled faces as the Horizontal Upright model, but gave the most prominence to vertical (0°) or oblique (45° and 135°) orientations instead. Again, the Horizontal Upright model added more incremental variance than all three control models in OFA and FFA. It was also the only model whose contribution increased along the hierarchy. What became prominent was therefore horizontal content within upright faces specifically, not upright faces in general.

While Horizontal Scrambled explained no significant variance in any region, the Horizontal Inverted model did in V1 and V2. There, it also added significantly more incremental variance than the Horizontal Upright model (Table 1). However, the Horizontal Inverted model did not explain more variance than control models centered on vertical and oblique orientations in inverted faces. Its contribution also did not increase significantly along the hierarchy. V1 and V2 thus did not favor horizontal content over other orientations in inverted faces. Yet, why the Horizontal Inverted model explained more variance in V1 and V2 than the Horizontal Upright model remains open.

Together, these results suggest that orientation coding is selectively transformed along the ventral visual hierarchy, with horizontal orientation becoming increasingly prominent only for upright faces, for which it is behaviorally informative. This is in line with ventral stream representations being organized by behavioral relevance^18–21^. Notably, this reorganization did not require an explicit identity-related task in the scanner. It may therefore be built into how these regions represent faces, possibly shaped by long-term experience with what is informative^28,42^. Previous work linked low-level biases in high-level areas to the statistics of features in natural images^12^. Since inverted faces contain the same horizontal content as upright faces, such statistics-based accounts would predict that horizontal orientation becomes prominent for both upright and inverted faces. Yet our results show that horizontal orientation became prominent in FFA only for upright faces. The presence of a low-level feature in the image was therefore not enough. Its prominence depended on its informativeness within the stimulus.

Several limitations should be considered. First, subjects did not perform an identity task in the scanner. We measured the behavioral informativeness of horizontal orientation in a separate task, performed outside the scanner. While the prominence of horizontal orientation for upright faces emerged without active recognition, an in-scanner identity recognition task could track this behavior-related transformation directly. Second, our blocked fMRI design did not allow us to examine how this reorganization unfolds over time. An increase along the hierarchy does not necessarily reflect strictly sequential processing. Previous work shows that face selectivity increases from posterior to anterior regions, yet face-selective activity emerges largely concurrently across these regions, challenging a strictly feedforward account^34,43^. Our results show that horizontal orientation becomes increasingly prominent for upright faces along this axis, but cannot determine whether this increase arises from feedforward, feedback, or recurrent processing. Finally, the computations underlying this reorganization remain unclear. The representational geometry of orientation coding can be warped when neural resources are allocated unevenly across orientations, stretching distances around some of them^44,45^. Similar warping along the hierarchy could make informative orientations more prominent at higher stages^46^, but this remains an open question.

Our findings show that low-level features, such as orientation content, are neither discarded nor preserved unchanged along the ventral visual stream. Their prominence instead increasingly aligns with their behavioral informativeness. Which features stand out in higher visual areas may thus depend on how informative they are for a given stimulus. If this principle is general, informative features for other categories should also become increasingly prominent along the hierarchy. Testing other categories and feature dimensions could establish informativeness-dependent reorganization as a general principle of how representations change along the ventral visual stream. Such a principle would support recent proposals that ventral visual cortex is better understood through the behavioral relevance of visual properties than through stimulus category^18–21^.

## Methods

### Subjects

Nineteen healthy human right-handed adults (age 28.95 ± 5.74 years, 8 males) with no history of neurological disease completed three sessions of scanning each. Before scanning, visual acuity was assessed using the Freiburg Visual Acuity and Contrast Test (FrACT). All subjects had normal or corrected-to-normal vision (logMAR mean = −0.13 ± 0.13, decVA = 1.40 ± 0.38). Subjects provided their written informed consent and received financial compensation for their participation. The study was approved by the Comité d’Éthique Hospitalo-Facultaire at Université Catholique de Louvain (CEHF 2024/29NOV/526). Each subject performed the main experiment as well as a functional localizer to delineate key regions along the ventral visual hierarchy at the individual level.

### Stimuli

Stimuli for the main experiment were generated from 20 full-frontal grayscale images of unfamiliar human white faces (half male). All faces had a neutral expression. Each stimulus was a 550 × 550 pixel image consisting of a face (on average 339 pixels in height, 247 pixels in width) centered on a uniform gray background. Images subtended 11.3° × 11.3° of visual angle at a viewing distance of 175 cm. In these viewing conditions, face height was approximately 7° of visual angle.

Luminance values were rescaled from [0, 1] to [0.1, 0.9] to avoid pixel clipping during the next steps. Images were then filtered in the Fourier domain using wrapped log-Gabor filters peaking at six orientations (0°, 30°, 60°, 90°, 120°, 150°, where 90° corresponds to horizontal) with an angular bandwidth of 15° (standard deviation, Fig. 1a). Filters were broadband in spatial frequency, yielding a filter selective for orientation only. Face images naturally carry more energy at horizontal than at other orientations^15^. Mean luminance and RMS contrast within the face apertures of all images were therefore equalized to 0.45 and 0.035, respectively, so that all orientation bands carried the same energy. Full-spectrum (unfiltered) face images were included as an additional condition to allow comparison with orientation-filtered images, but these are not analyzed further in the present study.

Each face image was presented upright, inverted, and phase-scrambled (Fig. 1b). Inverted faces were generated by rotating each upright face image 180° clockwise. Phase-scrambled images were generated using an iterative procedure^29,30^, which consists of re-pasting the original face pixels in the image after each phase-scrambling iteration (500 iterations). This procedure ensures that the scrambled images share the spectral properties of the face region, avoiding contamination from the uniform gray background. Phase-scrambled images were masked with the face aperture extracted from the corresponding original upright face image and placed on a uniform gray background.

Stimuli for the functional localizer were drawn from the *fLoc* functional localizer package^47^ and included grayscale images of faces, hands, bodies, instruments, cars, and houses (20 exemplars per category). Each image depicted a different item placed on a phase-scrambled background generated from another randomly selected image from the *fLoc* database. We additionally included a scrambled condition from *fLoc*, giving a total of seven image categories. All stimuli were matched in luminance and RMS contrast to 0.45 and 0.035, respectively, to ensure consistency with the main experiment. At the start and end of each localizer run, we presented high-contrast checkerboards restricted either to the region covered by the faces in the main experiment or the background region of the screen, each contrast-reversing 4 times per second. Face checkerboards consisted of alternating black-and-white squares (50 px, ∼0.84 cycles/degree), confined to the average screen region occupied by face stimuli in the main experiment, allowing us to identify voxels in low-level visual areas that responded to the face region of our stimulus. Background checkerboards used larger squares (100 px, ∼0.42 cycles/degree) covering the remaining screen area, with the average face region masked out and filled with the uniform background gray (RGB: 0.50, 0.50, 0.50).

### Procedure

Each subject completed three fMRI sessions, during which they performed at least twenty runs of the main experiment and one run of the functional localizer. Stimuli were presented using PsychoPy (version 2021.2.3) on a NordicNeuroLab LCD Monitor (32-inch, 1920 × 1200 pixels, frame rate = 60 Hz) situated at the end of the scanner bore. Subjects viewed the stimuli via a mirror attached to the head coil, at a viewing distance of 175 cm.

#### Main experiment

Each main experimental run lasted for approximately 5.5 minutes, beginning and ending with 12 seconds of fixation, during which a small black fixation cross (30×30 pixels, 0.36° visual angle) and a large gray circular ring (diameter = 12° of visual angle) were presented. Subjects were instructed to maintain fixation on the central cross throughout the experimental run. A run contained 1 block per condition (i.e., 6 orientation-filtered and 1 full-spectrum conditions, shown either upright, inverted, or scrambled, plus 1 fixation block used to model the baseline hemodynamic response), making a total of 22 blocks per run. Each block lasted 12 seconds with 2 seconds of fixation between consecutive blocks. A block consisted of 15 trials of the same condition, with trial order randomized and face gender approximately balanced. Each trial consisted of a stimulus presented for 400 ms followed by a 400 ms inter-trial interval. The order of experimental blocks was pseudorandomized such that no condition followed another more than twice across the experiment.

Subjects performed an orthogonal luminance change detection task throughout the run. On 2 to 4 trials per block, the gray outer ring’s luminance briefly increased (RGB: 0.41, 0.41, 0.41 to 0.50, 0.50, 0.50), and subjects were instructed to press a button upon detecting this increase (Fig. 1c). They were provided with feedback about their accuracy after each run. Mean detection accuracy per scanning run was 85.7% (SD = 14.7%) across subjects, confirming successful task engagement. Mean accuracy ranged from 83.9% to 87.8% across the 18 orientation-filtered conditions. Accuracy did not differ significantly by condition (repeated-measures ANOVA [Greenhouse-Geisser corrected]: *F(*7.22, 129.95) = 1.59, *p* = .142, ε = .425, ηp² = .081), providing no evidence of condition-dependent engagement.

### Localizer experiment

A functional localizer run was used to delineate low-level and category-selective regions in each subject. The run lasted approximately 12 minutes. Throughout the run, a large diagonal fixation cross spanning 15.4° of visual angle was continuously displayed using thin gray diagonal lines (1-pixel linewidth, RGB: 0.41, 0.41, 0.41). To maintain engagement, subjects pressed a button in response to brief color changes of the fixation cross (from dim-gray, RGB: 0.41, 0.41, 0.41, to orange-red, RGB: 1.00, 0.27, 0.00; 2 per block).

The run began and ended with 12 seconds of fixation. Alternating blocks of face and background checkerboards were presented at the start and end of the run, contrast-reversing 4 times per second. These were separated from the category blocks by 12 seconds of fixation to avoid abrupt transitions between the high-contrast checkerboards and localizer images. In the category localizer blocks, images from seven visual categories (faces, bodies, hands, instruments, cars, houses, and scrambled images) were presented in separate blocks, drawn from a pool of 20 unique images per category^47^, with each category repeated 6 times across the run (42 category blocks in total). Each block consisted of 10 trials, with a 500 ms stimulus presentation followed by a 500 ms inter-trial interval (total block duration: 10 seconds). Blocks were separated by 2-second fixation intervals. The block order was pseudorandomized for each subject, such that consecutive blocks never showed the same category and no category followed another more than twice.

### Behavioral face identity recognition

To confirm that horizontal orientation is behaviorally informative for face identity recognition in the subject sample of this study, we tested subjects on an identity-recognition task after they had completed all fMRI sessions. The task was implemented using PsychoPy Builder and hosted on Pavlovia (version 2024.1.5). Stimuli were drawn from the celebrity face set used in Dumont et al.^36^ and consisted of near-frontal face images of 10 famous American or British white male actors (4 images per identity). They were orientation-filtered across six orientations (0°–150°, 30° steps, 15° standard deviation) as in the fMRI experiment. Images were presented in upright and inverted configurations (Fig. 2a).

Each trial began with a 500 ms fixation cross, followed by a 500 ms probe face, then a 200 ms pink-noise mask to disrupt the visual trace of the probe. The target face then appeared and remained on screen until response, or for a maximum of 4 seconds. Subjects judged whether the probe and target images showed the same or different identity via button press. On same-identity trials, probe and target were different images of the same person. On different-identity trials, they showed two different people.

Before analysis, we excluded trials with unusually fast or slow responses. A trial was excluded if its log response time was more than 2.5 standard deviations from the subject’s mean log response time. For each orientation, we then computed sensitivity (d′) from hit and false alarm rates, giving a measure of identity recognition performance at that orientation. This analysis tested whether horizontal orientation is more informative for face identity recognition in this sample, consistent with prior findings^15,16,24,25^.

### MRI acquisition

Imaging data were acquired using a 3T GE Signa Premier MRI scanner and a 48-channel head coil, located at Cliniques Universitaires UCL Saint-Luc in Brussels. Structural T1-weighted images were acquired using a 3D MPRAGE sequence (1 × 1 × 1 mm, FOV = 256 mm, TI = 900 ms, FA = 8°) and used for cortical surface reconstruction and registration of functional data. Functional images were acquired using a gradient-echo EPI sequence sensitive to blood oxygenation level-dependent (BOLD) contrast. Thirty-two axial slices were acquired with 2.4 mm isotropic resolution (FOV = 240 mm, TR = 2000 ms, TE = 30 ms, FA = 90°). The slices provided partial coverage of the brain, focused on ventral occipitotemporal cortex, including low-level areas and ventral category-selective regions.

### fMRI data processing

fMRI data were preprocessed using fMRIPrep^48^ version 23.1.4. Preprocessing included intensity non-uniformity correction, skull stripping, brain tissue segmentation, and cortical surface reconstruction^49–51^. Functional data were motion-corrected^52^, slice-time corrected, and co-registered to the T1w reference using boundary-based registration with six degrees of freedom^53^. On average, mean maximum absolute displacement was 1.7 ± 0.32 mm. Functional data were resampled to native space and MNI152NLin2009cAsym standard space. Frames exceeding a framewise displacement threshold of 0.5 mm^54^ or 1.5 standardized DVARS were flagged as motion outliers.

Functional data were spatially smoothed with a 5 mm FWHM Gaussian kernel and high-pass filtered (cutoff = 400 s) to remove low-frequency scanner drift, using Gaussian-weighted least-squares regression. To estimate the response evoked by each experimental condition, a general linear model (GLM) was specified separately for each run in FEAT (FMRI Expert Analysis Tool; FSL^55^). Each experimental condition was modeled as a separate regressor, defined by its block onset and duration, convolved with a canonical double-gamma hemodynamic response function. Temporal derivatives of each condition regressor were also included to account for small timing differences in the hemodynamic response across voxels and sessions. Six motion parameters, low-frequency cosine regressors, and motion outlier regressors (where present) were included as nuisance regressors. This analysis yielded a parameter estimate (beta) image for each condition and run.

### Regions of interest (ROI)

To delineate key regions across the ventral visual hierarchy, a GLM was estimated in FEAT for each localizer run. Each condition (faces, bodies, hands, instruments, houses, cars, scrambled, face checkerboards, background checkerboards, fixation) was modeled as a boxcar regressor with the appropriate block onset and duration, convolved with a canonical hemodynamic response function, together with the same motion and nuisance regressors as in the main GLM (temporal derivatives, six motion parameters, motion outliers, and low-frequency cosines).

We defined seven ROIs along the ventral visual hierarchy in each subject’s native space (Fig. 1d, Supplementary Table 1). V1 was first defined anatomically in each subject’s native space using the probabilistic Hinds atlas^56^ as implemented in FreeSurfer. To identify the portion of V1 responding to the visual field location of main experimental stimuli, we contrasted responses to face checkerboards versus background checkerboards in the localizer (see Stimuli). Voxels showing a significant response to face checkerboards over background checkerboards (threshold Z > 3.1, cluster-corrected at p < .05) that overlapped with the anatomical V1 label were retained, yielding a V1 ROI that is both anatomically constrained and functionally selective for the face stimulus region^30,57^. V2 and V4 were defined anatomically in each subject’s native space using the probabilistic atlas of Wang et al.^58^, implemented via neuropythy.

Category-selective regions along the ventral visual hierarchy were defined using standard functional contrasts^47^. Lateral occipital complex (LOC) was defined from the contrast non-face objects > scrambled images^59^, selecting the most selective cluster exceeding Z > 3.1 within the lateral occipital lobe. The occipital face area (OFA) and fusiform face area (FFA) were defined from the contrast faces > all non-face object categories (bodies, hands, instruments, houses, cars, scrambled images), selecting the most selective cluster exceeding Z > 3.1 within posterior occipital cortex and the fusiform gyrus, respectively. To ensure spatial independence, LOC and OFA masks were explicitly constrained to remove any overlap. Scene-preferring parahippocampal place area (PPA) was defined from the contrast houses > all other categories, selecting the most selective cluster exceeding Z > 3.1 within the parahippocampal gyrus. PPA was included as a control region. Because PPA is not face-selective, horizontal orientation in face images is not expected to be functionally informative for PPA, and no informativeness-based structure should be observed there. ROIs were first identified separately in each hemisphere and then combined across hemispheres for the main analyses. Because face-selective regions are often right-lateralized, we also repeated the key analyses separately for left and right OFA and FFA (Supplementary Figs. 2 and 3; Supplementary Tables 10 and 13). Across subjects, ROIs were moderately sized and showed robust category selectivity; mean ROI size (in native functional space) and MNI152 coordinates for all ROIs are reported in Supplementary Table 1.

### Representational Similarity Analysis (RSA)

We used Representational Similarity Analysis (RSA^31^) to track how the representational geometry of orientation changes across the ventral visual system. For each subject’s ROIs, we constructed neural representational dissimilarity matrices (RDMs), capturing the pairwise differences in neural response patterns across all orientation and stimulus conditions. Because RDMs capture relative differences between conditions rather than absolute response levels, this geometry stays comparable across regions even when overall response magnitude differs^31^. We then compared these neural RDMs to model RDMs derived from low-, mid-, and high-level stimulus properties (described below). This allowed us to control for general stimulus properties and isolate the contribution of orientation informativeness to the neural geometry.

### Neural RDMs

In each subject, activity patterns in each ROI were extracted by applying binary ROI masks to the run-level beta images. We then computed crossnobis (cross-validated Mahalanobis) distances^60^ between activity patterns for all condition pairs using a leave-one-run-out cross-validation scheme, in which the pattern difference between two conditions was estimated from all but one run and evaluated on the held-out run. Prior to distance estimation, each run’s mean pattern across conditions was subtracted to remove run-level baseline differences. Pattern differences were noise-normalized using a precision matrix, to account for correlated noise across voxels. We estimated this matrix from the first-level GLM residuals, using rsatoolbox^61^. For each fold, residuals from the training runs were pooled and used to normalize the held-out run. Before pooling, residuals were demeaned run-wise, so that baseline offsets between runs were not mistaken for correlated noise. We applied diagonal shrinkage regularization, with degrees of freedom set by the rank of the design matrix. These noise-normalized distances were then averaged across folds, yielding an 18×18 RDM (6 orientations × 3 stimulus types) per subject and ROI (Fig. 3a). This procedure yields unbiased estimates of condition dissimilarity that are expected to be zero under the null hypothesis of no difference between conditions. Because the estimator is centered around zero under this null condition, random sampling fluctuations can produce negative values, particularly when the true dissimilarity is small compared to the noise.

### Model RDMs

To characterize the representational geometry reflected in the neural RDMs, we constructed model RDMs that captured different stimulus properties. We organized these models into four groups. The first three groups captured factors that could shape neural geometry regardless of the informativeness carried by the orientation. These were the orientation of each condition (Orientation Effects), the physical content of the images (Image Statistics), and stimulus class (Image Class). Together, they formed the base models (Fig. 3b). The fourth group, Horizontal Special, tested whether neural geometry tracked the informativeness of horizontal orientation beyond the base models.

The first group, Orientation Effects, captured known properties of orientation coding. These models depended only on the orientation of each condition, regardless of stimulus type. They tested whether orientation alone could explain neural geometry. The Veridical orientation model captured dissimilarity between orientations based on the circular distance between their orientation filters.

Because orientation is periodic (180° cycle), distances were computed on a circular scale (e.g., 0° and 180° were treated as identical) and normalized to a maximum of 1. The Cardinal-Oblique model captured the well-established difference between cardinal and oblique orientations, seen both in behavior and in low-level visual cortex^62–64^. The direction of this difference varies with stimulus content and contrast^65–67^. The model therefore grouped the two cardinal orientations (0°, 90°) and the four oblique orientations (30°, 60°, 120°, 150°) separately, without assuming that either group evokes stronger responses. This allowed us to test for a horizontal advantage beyond a general cardinal-oblique distinction.

The second group, Image Statistics, captured low- and mid-level features computed directly from the images. The Pixel model captured raw image-level differences based on their flattened grayscale pixel values. Mean luminance and RMS contrast were equalized across all images (see Stimuli).

Differences in orientation energy could nonetheless remain between images, for example from the spread of each filter into neighboring orientations, or from small spectral shifts caused by scrambling. The Fourier energy model accounted for these residual differences. It described each image by its orientation energy profile, extracted from the 2D Fourier power spectrum (180 bins). The Texture model captured mid-level texture features^37,68^, based on Portilla–Simoncelli^22^ texture statistics computed from a steerable pyramid decomposition (4 scales, 6 orientations) of each image. These statistics summarize each image using a combination of marginal, correlation, cross-scale, and cross-orientation measures, capturing its overall texture structure. For all three models, Euclidean distance was computed between every pair of images from two conditions and averaged to obtain one dissimilarity value per condition pair.

The third group, Image Class, captured categorical distinctions between the stimuli. The Stimulus Type model treated conditions within the same stimulus type (upright, inverted, or scrambled) as similar and conditions from different types as dissimilar. The Face-NoFace model captured whether a face was present, grouping upright and inverted faces together and treating scrambled images as a separate group. Together, these seven models formed the base model set used throughout our analyses (Fig. 3b).

To test whether orientation informativeness contributed to how orientation coding changes across the hierarchy, over and above the variance already explained by the base models, we constructed three hypothesis RDMs, the Horizontal Special models (Fig. 3c). For each condition, we assigned a horizontalness value based on its orientation, using an idealized cos² tuning function centered on horizontal (90°). This value peaked at 1 for horizontal and fell smoothly to 0 for vertical (0°), so conditions closer to horizontal received higher values. Each model (Horizontal Upright, Horizontal Inverted, Horizontal Scrambled) retained these values for one stimulus type and set them to zero for the other two. Dissimilarity was the absolute difference in horizontalness between each pair of the 18 conditions. Since horizontal content is informative for upright face processing only, Horizontal Inverted and Horizontal Scrambled models served as controls, applying the same orientation structure to stimuli for which horizontal content is not informative. If neural geometry tracks informativeness, only the Horizontal Upright model should explain increasing variance along the ventral visual hierarchy.

To test whether effects were specific to horizontal orientation, we constructed control models that applied the same tuning to other orientations. For upright faces, the Vertical Upright, Oblique45 Upright, and Oblique135 Upright models were built with the same separation between upright faces and the other stimulus types as the Horizontal Upright model, but with the cos² tuning function centered on 0°, 45°, or 135° instead of 90° (Fig. 6a). Control models for inverted and scrambled faces were built in the same way (Supplementary Fig. 6, Supplementary Table 17). We centered the oblique control models halfway between the cardinal orientations. Each oblique filter orientation lies closer to one cardinal (30° and 150° to vertical, 60° and 120° to horizontal), so controls centered on them would overlap strongly with Horizontal Upright or Vertical Upright (r = .69). Because no stimuli were filtered at 45° or 135°, however, the oblique models gave their highest weight to two filter orientations (30° and 60°, or 120° and 150°), making their predictions coarser than those of Horizontal Upright and Vertical Upright models. We therefore also tested controls centered on each filter orientation (Supplementary Fig. 4).

With cos² tuning, models centered on orthogonal orientations (90° apart, such as horizontal and vertical, or 45° and 135°) predict identical dissimilarities within a stimulus type. For example, 30° and 60° differ by .5 in both Horizontal Upright (.25 vs. .75) and Vertical Upright (.75 vs. .25) models. The two models thus produce the same upright–upright RDM block (Fig. 6a). The same applies to the two oblique models. We therefore repeated the analysis with a narrower cos⁴ tuning function, which breaks this symmetry (Supplementary Fig. 5a). Each model then predicts distinct dissimilarities within a stimulus type as well.

### Noise ceiling

To assess how much of the reliable structure in the neural RDMs the full regression captured, we computed a noise ceiling for each ROI^69^. The noise ceiling estimates the highest correlation any model could achieve, given between-subject variability in that ROI. The upper bound was the Pearson correlation between each subject’s RDM and the group mean RDM including that subject. The lower bound used the group mean RDM excluding that subject. For both bounds, correlations were Fisher z-transformed, averaged across subjects, and transformed back to r.

We evaluated the full regression with leave-one-subject-out (LOSO) cross-validation. For each held-out subject, we fit the full regression, with all ten models as predictors, to the mean RDM of the remaining subjects. The regularization parameter α was selected via a nested cross-validation, using only the training subjects. This ensured the held-out subject was never used during fitting. Full-regression fit was the Pearson correlation between the predicted RDM and the held-out subject’s RDM. Fits were Fisher z-averaged across subjects in the same way as the noise ceiling. We tested whether this fit exceeded chance with the permutation approach described in Statistical analyses, and compared it with the noise ceiling of each ROI (Fig. 3d).

### Ridge regression and unique variance (unique R²)

We used ridge regression to relate the neural RDMs to the model RDMs (base and Horizontal Special), within each subject and ROI. Ridge regression is particularly suited to this setting because the models were partially collinear (maximum pairwise Pearson r = .74; Supplementary Fig. 1), which can destabilize ordinary least squares estimates. Before fitting, all model RDMs were z-scored.

For each subject and ROI, we selected the regularization parameter α with a condition-aware cross-validation scheme across our 18 experimental conditions (6 orientations × 3 stimulus types). Because pairwise dissimilarities that share a condition are correlated, a standard random train/test split would leak information between training and test sets and inflate performance estimates. We instead used leave-one-condition-out cross-validation: in each fold, one condition was excluded, and all pairwise dissimilarities involving that condition were held out as the test set, with the regression trained on the remaining pairs. This was repeated once for each of the 18 conditions in turn, and performance was averaged across folds to score each candidate α. We searched over 50 logarithmically spaced α values (10⁻³ to 10³) and selected the α that maximized cross-validated R². The selected α was held fixed across all subsequent model comparisons to ensure fair assessment of relative model contributions.

Cross-validation was used only to select α. All reported R² values were computed in-sample with the selected α.

We first fit the full regression, with all ten models as predictors. To estimate the contribution of each model, we computed its unique variance (unique R²). Unique R² was the drop in in-sample R² when that model was removed from the full regression and the regression was refit with the same α.

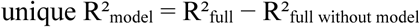

Unique R² therefore captures the variance a model explains beyond all others (Fig. 4). Unique R² was tested against chance with the permutation approach described in Statistical analyses.

### Incremental variance (ΔR²)

To test whether each Horizontal Special model added variance beyond the base models, we computed its incremental variance (ΔR²). For each subject and ROI, we first fit a regression with the base models only (Orientation Effects, Image Statistics, and Image Class). We then added each Horizontal Special model in turn (Horizontal Upright, Horizontal Inverted, Horizontal Scrambled) and refit the regression with the same pre-selected α. Incremental variance was defined as the change in in-sample R² when each Horizontal Special model (k) was added:

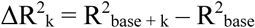

A positive ΔR² indicates that the Horizontal Special model adds variance to the neural RDM fit beyond the base models.

### Transformation across the hierarchy

To test whether incremental variance (ΔR²) added by the Horizontal Special models increases systematically as representations ascend the ventral hierarchy, we computed per-subject linear slopes of ΔR² over hierarchical position (V1=0, V2=1, V4=2, LOC=3, OFA=4, FFA=5), restricted to subjects with complete data across all ROIs (n = 18). This ordering approximates the posterior-to-anterior progression of the ventral visual hierarchy^5^. PPA was excluded from this analysis as horizontal orientation within face images is not functionally relevant for this scene-preferring region, hence no systematic trend was expected. For each subject, a simple ordinary least squares regression was fit through the six ROI-level ΔR² values, yielding one slope per subject. A positive slope indicates that the incremental variance added by a given Horizontal Special model increases from low-level to higher-level visual areas.

### Statistical analyses

To test whether horizontal orientations were informative for identity recognition, we analyzed behavioral d′ with a 2 (stimulus type) × 6 (orientation) repeated-measures ANOVA. Greenhouse–Geisser corrections were applied to all ANOVAs. Effect sizes are reported as partial eta squared (ηp²). A significant interaction would show that the effect of orientation differed between upright and inverted faces. To find the source of this difference, we tested the effect of orientation separately for upright and inverted faces (one-way repeated-measures ANOVAs). For each stimulus type with a significant effect of orientation, we then tested whether horizontal was the most informative orientation. To do so, we compared d′ at horizontal with d′ at each of the five remaining orientations (one-sided paired t-tests, BH-FDR corrected).

Unless stated otherwise, hypothesis tests for RSA used permutation-based inference at the group level. For tests on noise ceilings, model fits, and variance-explained values, we shuffled condition labels 10,000 times to build a null distribution. We then compared the observed statistic to this null distribution to obtain a p value, using a conservative (count+1)/(permutations+1) correction. For the hierarchy analysis, we shuffled ROI labels within each subject and recomputed the slope 10,000 times to build a null distribution. We then compared the observed mean slope with this null distribution to obtain a p value. Slopes were compared between models with the same procedure, applying the same shuffle to both models within each subject. Distances within and between stimulus types, and ΔR² between hemispheres, were compared with paired t-tests across subjects.

All p values were corrected for multiple comparisons using the Benjamini–Hochberg false discovery rate (FDR) procedure, applied separately within each family of tests. An alpha level of .05 was used throughout. The direction of each test (one- or two-sided) is indicated in the corresponding table. We computed 95% confidence intervals with bias-corrected and accelerated (BCa) bootstrap resampling (10,000 resamples), except for hemisphere comparisons, which used t-based intervals. Confidence intervals were uncorrected and centered on observed values, whereas p values were FDR-corrected and tested against a permutation null, so the two can occasionally disagree. All inferences were based on the FDR-corrected p values. Effect sizes are reported as Hedges’ *g*^70^. For paired t-tests, *g* was computed on the paired differences. For permutation tests against chance, *g* was computed as the observed mean minus the mean of the permutation null, divided by the standard deviation across subjects.

## Data availability

The neural and model RDMs supporting the findings of this study are included in the Zenodo archive at https://doi.org/10.5281/zenodo.24443202. Behavioral data and preprocessed fMRI data will be made available on Zenodo upon publication.

## Code availability

All analysis code, figure-generation scripts and statistical pipelines are archived on Zenodo at https://doi.org/10.5281/zenodo.24443202. The archive includes the neural and model RDMs needed to run the pipelines and reproduce the group-level statistics, tables and figures reported in the paper.

## Acknowledgements

We gratefully acknowledge Dr. Laurence Dricot (Institute of Neuroscience, UCLouvain) for her support in preparing the scanning protocol. We also thank Ece Kurnaz, Tanisha Arya, and Teodora Kitanovska (UCLouvain) for their help with data collection. We are grateful to Prof. Hans Op de Beeck (KU Leuven) for his guidance and for supporting this collaboration.

## Funding

This work was supported by the Fonds de la Recherche Scientifique – FNRS (F.R.S.-FNRS) under grant PDR T.0102.19 to V.G. V.G. is a Research Associate of the F.R.S.-FNRS.

## Author contributions

M.D. and V.G. conceived the study and formulated the hypotheses. M.D., A.I.C., J.S., and V.G. developed the methodology. M.D. created the stimuli, performed the experiments, and collected the data. M.D. and A.I.C. developed the analysis pipeline. M.D. performed the analyses and generated the figures. M.D., A.I.C. and V.G. interpreted the results. M.D. wrote the initial draft of the manuscript. M.D., A.I.C. and V.G. revised the manuscript. V.G. supervised the work, acquired funding and provided laboratory resources. All authors approved the final manuscript.

## Competing interests

The authors declare no competing interests.

## Notes

https://doi.org/10.5281/zenodo.24443203

### Competing Interest Statement

The authors have declared no competing interest.

