## Supplementary Information for "Transformation of orientation coding along the ventral visual system"

#### Supplementary Table 1. ROI sizes and MNI coordinates.

| ROI | Hemi | N | Voxels | x | y | z |
| --- | --- | --- | --- | --- | --- | --- |
| V1 | Right | 19 | 171 (97.9) | 20 (3.5) | -98 (3.3) | -5 (4.6) |
| | Left | 19 | 124 (56.6) | -18 (4.8) | -100 (2.4) | -4 (5.7) |
| V2 | Right | 19 | 443 (63.0) | 12 (1.0) | -89 (1.8) | 2 (1.7) |
| | Left | 19 | 409 (55.0) | -10 (1.6) | -92 (1.5) | 0 (1.8) |
| V4 | Right | 19 | 129 (15.6) | 28 (2.7) | -83 (2.9) | -11 (1.9) |
| | Left | 19 | 114 (17.8) | -24 (2.6) | -84 (3.1) | -12 (2.1) |
| LOC | Right | 18 | 168 (95.4) | 40 (4.8) | -85 (4.5) | -2 (5.7) |
| | Left | 18 | 160 (75.6) | -41 (4.2) | -85 (4.1) | -4 (4.9) |
| OFA | Right | 19 | 153 (117.6) | 40 (3.7) | -81 (5.7) | -12 (4.1) |
| | Left | 17 | 129 (113.9) | -41 (3.8) | -84 (6.0) | -12 (4.8) |
| FFA | Right | 19 | 153 (95.0) | 41 (3.8) | -54 (6.1) | -20 (2.7) |
| | Left | 19 | 114 (69.6) | -42 (4.0) | -56 (9.2) | -20 (3.4) |
| PPA | Right | 16 | 64 (47.4) | 28 (2.8) | -49 (5.1) | -10 (3.7) |
| | Left | 17 | 28 (27.3) | -27 (3.1) | -48 (6.7) | -12 (4.4) |

For each subject and hemisphere, coordinates are the median x, y and z (mm) of the ROI after nonlinear registration to MNI152NLin2009cAsym space. Voxel counts are from the native T1w-aligned functional space (2.4 mm isotropic) in which all analyses were run. N is the number of subjects in whom the ROI was identified. Values are means across subjects, with standard deviations in parentheses.

### Supplementary Table 2. Statistics on identity recognition behavior ($d'$)

#### a. 2 × 6 (stimulus types × orientations) repeated measures ANOVA on $d'$

| | $F$ | df | $\varepsilon$ | df (GG) | $p$ (GG) | $\eta p^2$ |
|---|---|---|---|---|---|---|
| Stimulus type | 156.74 | 1, 18 | 1.000 | 1.00, 18.00 | <.001 | .897 |
| Orientation | 8.76 | 5, 90 | .731 | 3.66, 65.80 | <.001 | .327 |
| Interaction | 2.83 | 5, 90 | .710 | 3.55, 63.91 | .037 | .136 |

#### b. Simple effects of orientation on $d'$ within each stimulus type

| | $F$ | df | $\varepsilon$ | df (GG) | $p$ (GG) | $\eta p^2$ |
|---|---|---|---|---|---|---|
| Upright | 8.93 | 5, 90 | .565 | 2.82, 50.82 | <.001 | .332 |
| Inverted | 2.02 | 5, 90 | .704 | 3.52, 63.35 | .111 | .101 |

#### c. Planned comparisons of $d'$ at horizontal (90°) against each other orientation, for upright faces.

| | $d'$(90°) | $d'$(other) | Mdiff (90°−other) | $t$ | df | pFDR (90° > other) | $g$ |
|---|---|---|---|---|---|---|---|
| 90° > 0° | 1.85 | 0.93 | 0.92 | 4.00 | 18 | .001 | 0.88 |
| 90° > 30° | 1.85 | 1.04 | 0.81 | 5.48 | 18 | <.001 | 1.20 |
| 90° > 60° | 1.85 | 1.64 | 0.21 | 1.97 | 18 | .041 | 0.43 |
| 90° > 120° | 1.85 | 1.68 | 0.17 | 1.19 | 18 | .124 | 0.26 |
| 90° > 150° | 1.85 | 1.39 | 0.46 | 2.62 | 18 | .014 | 0.58 |

$N = 19$. df are Greenhouse–Geisser corrected. In c, tests are one-sided paired t-tests, Benjamini–Hochberg FDR-corrected across the five comparisons. M_diff = mean $d'$ difference (90° minus other orientation). $g$ = Hedges' $g$ for the paired difference.

#### Supplementary Table 3. Noise ceiling in each neural ROI

| ROI | N | r (upper bound) | 95% CI (upper bound) | r (lower bound) | 95% CI (lower bound) | pFDR (NC lower > chance) | Hedges' g |
|---|---|---|---|---|---|---|---|
| V1 | 19 | .38 | [.31, .43] | .25 | [.19, .31] | <.001 | 1.60 |
| V2 | 19 | .26 | [.20, .32] | .06 | [.01, .12] | .005 | 0.47 |
| V4 | 19 | .32 | [.23, .41] | .18 | [.09, .26] | <.001 | 0.86 |
| LOC | 18 | .42 | [.34, .51] | .30 | [.22, .39] | <.001 | 1.43 |
| OFA | 19 | .50 | [.40, .60] | .41 | [.31, .52] | <.001 | 1.46 |
| FFA | 19 | .33 | [.25, .40] | .19 | [.12, .25] | <.001 | 1.15 |
| PPA | 17 | .24 | [.16, .31] | .02 | [-.03, .09] | .280 | 0.17 |

Upper and lower bounds of the noise ceiling (Pearson r, Fisher z-averaged across subjects) estimate the highest correlation any model could achieve in each ROI (see Methods). 95% CIs are BCa bootstrap intervals (10,000 resamples). Lower bounds were tested against chance by permutation, Benjamini–Hochberg FDR-corrected across ROIs. Hedges’ g is computed for the lower bound, against the permutation null. N is the number of subjects in whom the ROI was identified.

#### Supplementary Table 4. Full-regression fit and noise ceiling in each neural ROI

| ROI | N | fit r | 95% CI | % of NC (upper) | % of NC (lower) | pFDR (fit r > chance) | Hedges' g |
|---|---|---|---|---|---|---|---|
| V1 | 19 | .31 | [.22, .41] | 81.3 | 121.6 | <.001 | 1.11 |
| V2 | 19 | .14 | [.08, .21] | 54.4 | 224.2 | <.001 | 0.95 |
| V4 | 19 | .20 | [.12, .33] | 61.2 | 110.6 | <.001 | 0.61 |
| LOC | 18 | .32 | [.24, .41] | 75.8 | 104.9 | <.001 | 1.09 |
| OFA | 19 | .44 | [.34, .56] | 89.3 | 108.4 | <.001 | 1.22 |
| FFA | 19 | .21 | [.14, .29] | 64.3 | 111.7 | <.001 | 0.96 |
| PPA | 17 | .04 | [-.03, .11] | 16.8 | 181.1 | .272 | 0.18 |

Full-regression fit is the leave-one-subject-out cross-validated Pearson correlation between the predicted and held-out subject's RDM, Fisher z-averaged across subjects (see Methods). % of NC expresses the fit as a percentage of the noise-ceiling bound (Supplementary Table 3). 95% CIs are BCa bootstrap intervals (10,000 resamples). Fits were tested against chance by permutation, Benjamini–Hochberg FDR-corrected across ROIs. Hedges’ g is computed against the permutation null. N is the number of subjects in whom the ROI was identified.

#### Supplementary Figure 1.

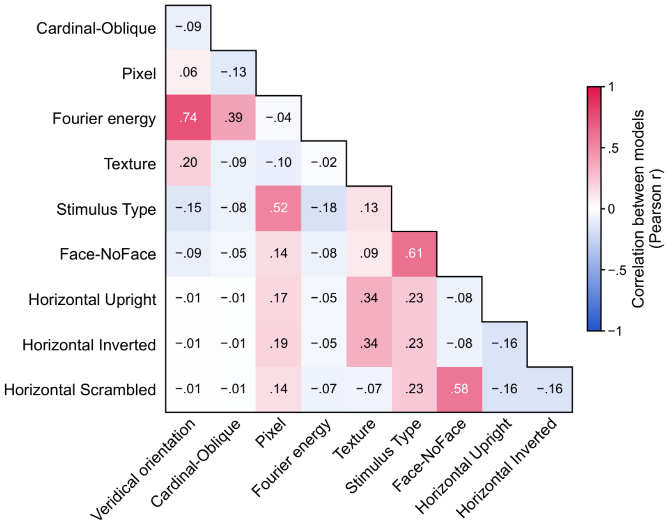


Supplementary Figure 2. Correlations between model RDMs. Pearson r between each pair of the ten model RDMs, computed across all condition pairs. Correlated models share variance that no single model can explain uniquely.

#### Supplementary Table 5. Unique variance explained by each model

| ROI | Model | N | Unique $R^2$ (mean) | 95% CI | pFDR ($R^2 \neq$ chance) | Hedges' g |
| --- | --- | --- | --- | --- | --- | --- |
| V1 | Veridical orientation | 19 | .001 | [.001, .003] | .993 | −0.40 |
| | Cardinal-Oblique | | .004 | [.002, .008] | .862 | −0.07 |
| | Pixel | | .005 | [.002, .011] | .110 | 0.23 |
| | Fourier energy | | .005 | [.003, .012] | .586 | 0.09 |
| | Texture | | .003 | [.001, .006] | .993 | −1.00 |
| | Stimulus Type | | .035 | [.022, .054] | <.001 | 0.88 |
| | Face-NoFace | | .010 | [.003, .025] | .036 | 0.24 |
| | Horizontal Upright | | .012 | [.005, .026] | .586 | 0.08 |

| | | | | | | |
|---|---|---|---|---|---|---|
| | Horizontal Inverted | | .028 | [.015, .061] | .009 | 0.37 |
| | Horizontal Scrambled | | .012 | [.006, .025] | .586 | 0.09 |
| V2 | Veridical orientation | 19 | .002 | [.001, .007] | .586 | 0.04 |
| | Cardinal-Oblique | | .003 | [.001, .005] | .993 | −0.41 |
| | Pixel | | .003 | [.002, .007] | .527 | 0.12 |
| | Fourier energy | | .005 | [.002, .015] | .586 | 0.05 |
| | Texture | | .004 | [.002, .006] | .993 | −0.67 |
| | Stimulus Type | | .010 | [.005, .018] | <.001 | 0.53 |
| | Face-NoFace | | .006 | [.003, .014] | .269 | 0.20 |
| | Horizontal Upright | | .006 | [.004, .009] | .993 | −0.51 |
| | Horizontal Inverted | | .025 | [.011, .055] | .015 | 0.32 |
| | Horizontal Scrambled | | .011 | [.005, .020] | .586 | 0.10 |
| V4 | Veridical orientation | 19 | .001 | [.001, .001] | .993 | −0.96 |
| | Cardinal-Oblique | | .002 | [.001, .004] | .993 | −0.65 |
| | Pixel | | .002 | [.001, .005] | .866 | −0.09 |
| | Fourier energy | | .003 | [.002, .005] | .993 | −0.33 |
| | Texture | | .006 | [.004, .011] | .932 | −0.18 |
| | Stimulus Type | | .008 | [.005, .014] | <.001 | 0.59 |
| | Face-NoFace | | .016 | [.008, .039] | <.001 | 0.39 |
| | Horizontal Upright | | .012 | [.005, .023] | .598 | 0.07 |
| | Horizontal Inverted | | .018 | [.009, .037] | .099 | 0.25 |
| | Horizontal Scrambled | | .011 | [.006, .020] | .757 | 0.02 |
| LOC | Veridical orientation | 18 | .001 | [.0005, .001] | .993 | −0.82 |
| | Cardinal-Oblique | | .003 | [.002, .005] | .993 | −0.56 |

| | | | | | | |
|---|---|---|---|---|---|---|
| | Pixel | | .003 | [.002, .005] | .527 | 0.19 |
| | Fourier energy | | .004 | [.003, .006] | .758 | −0.01 |
| | Texture | | .007 | [.003, .016] | .866 | −0.07 |
| | Stimulus Type | | .009 | [.005, .024] | <.001 | 0.46 |
| | Face-NoFace | | .033 | [.017, .058] | <.001 | 0.62 |
| | Horizontal Upright | | .017 | [.009, .030] | .262 | 0.27 |
| | Horizontal Inverted | | .010 | [.006, .015] | .757 | 0.00 |
| | Horizontal Scrambled | | .007 | [.003, .019] | .993 | −0.21 |
| OFA | Veridical orientation | 19 | .001 | [.001, .003] | .874 | −0.16 |
| | Cardinal-Oblique | | .002 | [.001, .004] | .993 | −0.68 |
| | Pixel | | .002 | [.001, .003] | .993 | −0.28 |
| | Fourier energy | | .003 | [.002, .006] | .932 | −0.18 |
| | Texture | | .015 | [.010, .023] | .014 | 0.55 |
| | Stimulus Type | | .012 | [.007, .023] | .002 | 0.59 |
| | Face-NoFace | | .065 | [.040, .098] | <.001 | 0.88 |
| | Horizontal Upright | | .022 | [.010, .048] | .008 | 0.31 |
| | Horizontal Inverted | | .013 | [.007, .023] | .332 | 0.20 |
| | Horizontal Scrambled | | .004 | [.002, .007] | .993 | −0.81 |
| FFA | Veridical orientation | 19 | .002 | [.001, .003] | .862 | −0.09 |
| | Cardinal-Oblique | | .003 | [.002, .004] | .993 | −0.55 |
| | Pixel | | .001 | [.001, .002] | .993 | −0.98 |
| | Fourier energy | | .006 | [.003, .013] | .342 | 0.16 |
| | Texture | | .011 | [.005, .021] | .330 | 0.17 |
| | Stimulus Type | | .007 | [.003, .012] | .002 | 0.45 |

| | | | | | | |
|---|---|---|---|---|---|---|
| | Face-NoFace | | .017 | [.009, .030] | <.001 | 0.50 |
| | Horizontal Upright | | .027 | [.013, .054] | .008 | 0.36 |
| | Horizontal Inverted | | .012 | [.007, .020] | .586 | 0.10 |
| | Horizontal Scrambled | | .010 | [.006, .016] | .760 | 0.01 |
| PPA | Veridical orientation | 17 | .001 | [.0005, .003] | .993 | −0.18 |
| | Cardinal-Oblique | | .003 | [.002, .004] | .993 | −0.45 |
| | Pixel | | .003 | [.001, .007] | .586 | 0.09 |
| | Fourier energy | | .005 | [.002, .008] | .586 | 0.10 |
| | Texture | | .007 | [.003, .015] | .785 | −0.03 |
| | Stimulus Type | | .003 | [.001, .011] | .085 | 0.20 |
| | Face-NoFace | | .006 | [.003, .011] | .330 | 0.25 |
| | Horizontal Upright | | .012 | [.006, .028] | .527 | 0.14 |
| | Horizontal Inverted | | .010 | [.005, .021] | .641 | 0.06 |
| | Horizontal Scrambled | | .007 | [.003, .018] | .874 | −0.11 |

Unique $R^2$ is the drop in in-sample $R^2$ when a single model is removed from the full regression (see Methods). Values are means across subjects. 95% CIs are BCa bootstrap intervals (10,000 resamples). Unique $R^2$ was tested against chance by permutation, two-sided, Benjamini–Hochberg FDR-corrected across all 70 tests (7 ROIs × 10 models). Hedges' g is computed against the mean of the permutation null. N is the number of subjects in whom the ROI was identified.

**Supplementary Table 6. Within vs between stimulus type distances in each ROI**

| ROI | N | Mean (within) | Mean (between) | Mdiff (between − within) | 95% CI | t | df | pFDR (between > within) | Hedges' g |
|---|---|---|---|---|---|---|---|---|---|
| V1 | 19 | .03 | .24 | .20 | [.14, .27] | 6.05 | 18 | <.001 | 1.33 |
| V2 | 19 | .03 | .09 | .06 | [.04, .09] | 4.71 | 18 | <.001 | 1.03 |
| V4 | 19 | .00 | .12 | .12 | [.08, .17] | 4.93 | 18 | <.001 | 1.08 |
| LOC | 18 | .07 | .26 | .19 | [.14, .29] | 5.17 | 17 | <.001 | 1.16 |

| | | | | | | | | | |
|---|---|---|---|---|---|---|---|---|---|
| OFA | 19 | .04 | .37 | .33 | [.25, .44] | 6.72 | 18 | <.001 | 1.48 |
| FFA | 19 | .05 | .17 | .13 | [.09, .20] | 4.62 | 18 | <.001 | 1.02 |
| PPA | 17 | -.01 | -.03 | -.02 | [-.06, .02] | -0.80 | 16 | .782 | -0.18 |

Values are mean crossnobis distances between condition pairs of the same stimulus type (within) and of different stimulus types (between), averaged across subjects. M_diff is the mean paired difference (between minus within). 95% CIs are BCa bootstrap intervals (10,000 resamples). Tests are one-sided paired t-tests, Benjamini–Hochberg FDR-corrected across the seven ROIs. Hedges' g is computed for the paired difference. N is the number of subjects in whom the ROI was identified.

#### Supplementary Table 7. Comparison of unique variance explained by Image Class models in each ROI

| ROI | N | Unique $R^2$ difference (Stimulus Type − Face-NoFace) | 95% CI | pFDR (Stimulus Type ≠ Face-NoFace) | Hedges' g |
|---|---|---|---|---|---|
| V1 | 19 | .025 | [.010, .045] | <.001 | 0.65 |
| V2 | 19 | .003 | [−.002, .012] | .216 | 0.37 |
| V4 | 19 | −.008 | [−.031, .002] | .010 | −0.16 |
| LOC | 18 | −.024 | [−.048, −.005] | <.001 | −0.42 |
| OFA | 19 | −.054 | [−.088, −.028] | <.001 | −0.71 |
| FFA | 19 | −.010 | [−.022, −.001] | <.001 | −0.32 |
| PPA | 17 | −.003 | [−.007, −.0002] | .374 | −0.05 |

Unique $R^2$ difference is the mean paired difference in unique $R^2$ between the Stimulus Type and Face-NoFace models, across subjects (see Methods). 95% CIs are BCa bootstrap intervals (10,000 resamples). Differences were tested two-sided against a condition-label permutation null, Benjamini–Hochberg FDR-corrected across the seven ROIs. Hedges' g is computed against the mean of the permutation null. N is the number of subjects in whom the ROI was identified.

#### Supplementary Table 8. Comparison of unique variance explained by Horizontal Special models in each ROI

| ROI | Model 1 | Model 2 | N | Unique $R^2$ difference (Model 1 − Model 2) | 95% CI | pFDR (Model 1 ≠ Model 2) | Hedges' g |
| --- | --- | --- | --- | --- | --- | --- | --- |
| V1 | Horizontal Upright | Horizontal Inverted | 19 | −.016 | [−.048, −.002] | .029 | −0.31 |
| | | Horizontal Scrambled | | −.0001 | [−.012, .014] | .986 | −0.01 |
| | Horizontal Inverted | Horizontal Scrambled | | .016 | [−.001, .046] | .030 | 0.30 |
| V2 | Horizontal Upright | Horizontal Inverted | 19 | −.019 | [−.050, −.005] | .010 | −0.39 |
| | | Horizontal Scrambled | | −.005 | [−.013, .0002] | .411 | −0.30 |
| | Horizontal Inverted | Horizontal Scrambled | | .014 | [−.003, .045] | .029 | 0.26 |
| V4 | Horizontal Upright | Horizontal Inverted | 19 | −.006 | [−.021, .005] | .340 | −0.20 |
| | | Horizontal Scrambled | | .001 | [−.008, .012] | .907 | 0.04 |
| | Horizontal Inverted | Horizontal Scrambled | | .007 | [−.004, .027] | .275 | 0.20 |
| LOC | Horizontal Upright | Horizontal Inverted | 18 | .007 | [−.003, .020] | .355 | 0.25 |
| | | Horizontal Scrambled | | .010 | [.004, .020] | .159 | 0.56 |
| | Horizontal Inverted | Horizontal Scrambled | | .003 | [−.007, .009] | .670 | 0.19 |

| | | | | | | | |
|---|---|---|---|---|---|---|---|
| OFA | Horizontal Upright | Horizontal Inverted | 19 | .009 | [−.006, .030] | .077 | 0.21 |
| | | Horizontal Scrambled | | .018 | [.005, .043] | .004 | 0.42 |
| | Horizontal Inverted | Horizontal Scrambled | | .009 | [.003, .018] | .071 | 0.52 |
| FFA | Horizontal Upright | Horizontal Inverted | 19 | .015 | [.001, .041] | .028 | 0.33 |
| | | Horizontal Scrambled | | .017 | [.003, .042] | .020 | 0.37 |
| | Horizontal Inverted | Horizontal Scrambled | | .001 | [−.004, .010] | .820 | 0.09 |
| PPA | Horizontal Upright | Horizontal Inverted | 17 | .002 | [−.008, .015] | .792 | 0.07 |
| | | Horizontal Scrambled | | .005 | [−.003, .014] | .492 | 0.22 |
| | Horizontal Inverted | Horizontal Scrambled | | .003 | [−.008, .013] | .737 | 0.11 |

Unique $R^2$ difference is the mean paired difference in unique $R^2$ between two Horizontal Special models, across subjects (see Methods). 95% CIs are BCa bootstrap intervals (10,000 resamples). Differences were tested two-sided against a condition-label permutation null, Benjamini–Hochberg FDR-corrected across all ROI × model-pair comparisons. Hedges’ g is computed against the mean of the permutation null. N is the number of subjects in whom the ROI was identified.

**Supplementary Table 9. Incremental variance ($\Delta R^2$) added by each Horizontal Special model in each ROI.**

| ROI | Model | N | $\Delta R^2$ (mean) | 95% CI | pFDR ($\Delta R^2 \neq$ chance) | Hedges' g |
|---|---|---|---|---|---|---|
| V1 | Horizontal Upright | 19 | .010 | [.006, .019] | .908 | −0.14 |
| | Horizontal Inverted | | .027 | [.014, .063] | .048 | 0.31 |
| | Horizontal Scrambled | | .012 | [.006, .023] | .752 | −0.01 |

| | | | | | | |
|---|---|---|---|---|---|---|
| V2 | Horizontal Upright | 19 | .007 | [.004, .018] | .908 | −0.18 |
| | Horizontal Inverted | | .023 | [.009, .069] | .038 | 0.23 |
| | Horizontal Scrambled | | .010 | [.005, .021] | .698 | 0.04 |
| V4 | Horizontal Upright | 19 | .016 | [.007, .039] | .307 | 0.14 |
| | Horizontal Inverted | | .018 | [.010, .036] | .178 | 0.26 |
| | Horizontal Scrambled | | .008 | [.004, .015] | .908 | −0.32 |
| LOC | Horizontal Upright | 18 | .019 | [.010, .031] | .159 | 0.33 |
| | Horizontal Inverted | | .014 | [.008, .020] | .414 | 0.23 |
| | Horizontal Scrambled | | .004 | [.001, .007] | .998 | −1.03 |
| OFA | Horizontal Upright | 19 | .028 | [.013, .054] | .002 | 0.37 |
| | Horizontal Inverted | | .020 | [.013, .031] | .052 | 0.43 |
| | Horizontal Scrambled | | .004 | [.001, .007] | .998 | −1.13 |
| FFA | Horizontal Upright | 19 | .031 | [.016, .061] | .002 | 0.42 |
| | Horizontal Inverted | | .014 | [.008, .025] | .367 | 0.19 |
| | Horizontal Scrambled | | .008 | [.004, .015] | .908 | −0.22 |
| PPA | Horizontal Upright | 17 | .012 | [.007, .021] | .698 | 0.03 |
| | Horizontal Inverted | | .009 | [.005, .013] | .908 | −0.30 |
| | Horizontal Scrambled | | .008 | [.004, .017] | .908 | −0.26 |

$\Delta R^2$ is the increase in in-sample $R^2$ when a Horizontal Special model is added to the base models (Orientation Effects, Image Statistics, and Image Class). Values are means across subjects. 95% CIs are BCa bootstrap intervals (10,000 resamples). $\Delta R^2$ was tested two-sided against a condition-label permutation null, Benjamini–Hochberg FDR-corrected across all 21 tests (7 ROIs × 3 models). Hedges' g is computed against the mean of the permutation null. N is the number of subjects in whom the ROI was identified.

#### Supplementary Figure 3.

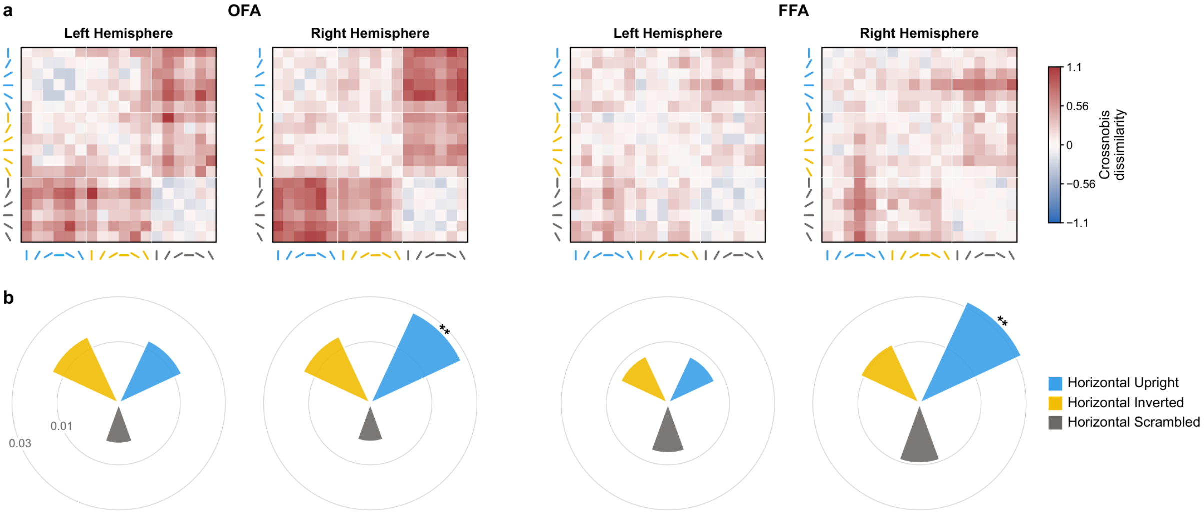


**Supplementary Figure 2. Hemisphere-specific incremental variance added by the Horizontal Special models.** a Group-mean crossnobis RDMs for the left and right OFA and FFA. Conditions are ordered by stimulus type (blue, upright; yellow, inverted; gray, scrambled) and orientation (line icons). b Mean $\Delta R^2$ over the base models for each Horizontal Special model. Wedge area is proportional to mean $\Delta R^2$. All plots share one scale. Rings mark $\Delta R^2 = .01$ and $.03$. Asterisks mark $\Delta R^2$ significantly different from chance (*$pFDR < .05$, **$pFDR < .01$, ***$pFDR < .001$; condition-label permutation test, BH-FDR-corrected across all 12 ROI × model tests).

#### Supplementary Table 10. Hemisphere-specific incremental variance added by the Horizontal Special models.

##### a. Incremental variance ($\Delta R^2$) added by each Horizontal Special model in each hemisphere of OFA and FFA.

| ROI | Model | N | $\Delta R^2$ (mean) | 95% CI | pFDR ($\Delta R^2 \neq$ chance) | Hedges' g |
| --- | --- | --- | --- | --- | --- | --- |
| lOFA | Horizontal Upright | 18 | .013 | [.007, .026] | .413 | 0.19 |
| | Horizontal Inverted | | .014 | [.009, .026] | .295 | 0.27 |
| | Horizontal Scrambled | | .004 | [.001, .014] | .996 | -0.46 |
| rOFA | Horizontal Upright | 19 | .027 | [.011, .063] | .010 | 0.29 |
| | Horizontal Inverted | | .015 | [.008, .024] | .462 | 0.18 |

| | | | | | | |
|---|---|---|---|---|---|---|
| | Horizontal Scrambled | | .004 | [.001, .011] | .996 | -0.81 |
| lFFA | Horizontal Upright | 19 | .007 | [.004, .012] | .966 | -0.22 |
| | Horizontal Inverted | | .007 | [.004, .016] | .966 | -0.16 |
| | Horizontal Scrambled | | .007 | [.004, .010] | .966 | -0.36 |
| rFFA | Horizontal Upright | 19 | .033 | [.018, .066] | .002 | 0.43 |
| | Horizontal Inverted | | .011 | [.008, .017] | .824 | 0.02 |
| | Horizontal Scrambled | | .009 | [.005, .019] | .966 | -0.10 |

**b. Comparison of $\Delta R^2$ between the right and left hemispheres.**

| ROI | Model | N | Mean R | Mean L | Mdiff (Right − Left) | 95% CI | t | df | pFDR (Right ≠ Left) | Hedges' g |
|---|---|---|---|---|---|---|---|---|---|---|
| OFA | Horizontal Upright | 18 | .028 | .013 | .015 | [-.012, .042] | 1.15 | 17 | .536 | 0.26 |
| | Horizontal Inverted | | .015 | .014 | .001 | [-.010, .012] | 0.18 | 17 | .893 | 0.04 |
| | Horizontal Scrambled | | .004 | .004 | -.0005 | [-.008, .007] | -0.14 | 17 | .893 | -0.03 |
| FFA | Horizontal Upright | 19 | .033 | .007 | .026 | [.005, .048] | 2.57 | 18 | .117 | 0.56 |
| | Horizontal Inverted | | .011 | .007 | .004 | [-.0005, .008] | 1.87 | 18 | .232 | 0.41 |

| | | | | | | | | | | |
|---|---|---|---|---|---|---|---|---|---|---|
| | Horizontal Scrambled | | .009 | .007 | .003 | [-.004, .010] | 0.84 | 18 | .618 | 0.18 |

$\Delta R^2$ is the increase in in-sample $R^2$ when a Horizontal Special model is added to the base models (see Methods). Values are means across subjects. In a, $\Delta R^2$ was tested against chance in each hemisphere ROI with two-sided permutation tests (12 tests, 4 ROIs × 3 models), with 95% BCa bootstrap CIs; Hedges’ g is computed against the mean of the permutation null. In b, $\Delta R^2$ was compared between hemispheres with two-sided paired t-tests (6 tests, 2 ROIs × 3 models); M_diff is the mean paired difference (right minus left), with t-based 95% CIs (uncorrected), and Hedges’ g is computed on the paired difference. Tests are Benjamini–Hochberg FDR-corrected within each part. N is the number of subjects in whom the ROI was identified.

#### Supplementary Table 11. Change in $\Delta R^2$ along the ventral visual system for the Horizontal Special models.

| Model | N | Mean slope | 95% CI | pFDR (slope ≠ 0) | Hedges' g |
|---|---|---|---|---|---|
| Horizontal Upright | 18 | 0.0052 | [0.0022, 0.0101] | .004 | 0.60 |
| Horizontal Inverted | | −0.0025 | [−0.0113, 0.0008] | .143 | −0.22 |
| Horizontal Scrambled | | −0.0015 | [−0.0036, 0.000002] | .0504 | −0.37 |

Slope is the per-subject linear slope of $\Delta R^2$ across ROIs ordered along the ventral visual system (V1, V2, V4, LOC, OFA, and FFA), expressed as change in $\Delta R^2$ per hierarchy step (see Methods). Values are means across subjects. 95% CIs are BCa bootstrap intervals (10,000 resamples). Mean slopes were tested two-sided against a permutation null in which each subject’s ROI-position labels were shuffled independently (10,000 permutations), Benjamini–Hochberg FDR-corrected across the three models. Hedges’ g is computed against the mean of the permutation null. N is the number of subjects with data in all six ROIs.

**Supplementary Table 12. Incremental variance ($\Delta R^2$) added by each upright orientation model in each ROI.**

| ROI | Model | N | $\Delta R^2$ (mean) | 95% CI | pFDR ($\Delta R^2 \neq$ chance) | Hedges' g |
| --- | --- | --- | --- | --- | --- | --- |
| V1 | Horizontal Upright | 19 | .010 | [.006, .019] | .804 | −0.14 |
| | Vertical Upright | | .023 | [.008, .052] | .192 | 0.21 |
| | Oblique45 Upright | | .016 | [.008, .031] | .309 | 0.17 |
| | Oblique135 Upright | | .017 | [.009, .030] | .273 | 0.21 |
| V2 | Horizontal Upright | 19 | .007 | [.004, .019] | .855 | −0.18 |
| | Vertical Upright | | .012 | [.008, .021] | .413 | 0.15 |
| | Oblique45 Upright | | .016 | [.009, .031] | .204 | 0.24 |
| | Oblique135 Upright | | .008 | [.005, .012] | .824 | −0.24 |
| V4 | Horizontal Upright | 19 | .016 | [.007, .039] | .273 | 0.14 |
| | Vertical Upright | | .018 | [.008, .047] | .238 | 0.18 |
| | Oblique45 Upright | | .010 | [.005, .022] | .756 | −0.05 |
| | Oblique135 Upright | | .010 | [.004, .030] | .775 | −0.06 |
| LOC | Horizontal Upright | 18 | .019 | [.010, .031] | .204 | 0.33 |
| | Vertical Upright | | .006 | [.003, .013] | .906 | −0.46 |
| | Oblique45 Upright | | .020 | [.011, .032] | .192 | 0.40 |
| | Oblique135 Upright | | .006 | [.003, .012] | .906 | −0.56 |
| OFA | Horizontal Upright | 19 | .028 | [.014, .056] | .003 | 0.37 |
| | Vertical Upright | | .011 | [.006, .020] | .756 | −0.02 |
| | Oblique45 Upright | | .015 | [.008, .028] | .273 | 0.20 |
| | Oblique135 Upright | | .014 | [.007, .035] | .309 | 0.12 |
| FFA | Horizontal Upright | 19 | .031 | [.016, .061] | .003 | 0.42 |

| | | | | | | |
|---|---|---|---|---|---|---|
| | Vertical Upright | | .012 | [.007, .020] | .470 | 0.12 |
| | Oblique45 Upright | | .017 | [.007, .051] | .204 | 0.18 |
| | Oblique135 Upright | | .015 | [.009, .023] | .273 | 0.29 |
| PPA | Horizontal Upright | 17 | .012 | [.007, .022] | .657 | 0.03 |
| | Vertical Upright | | .008 | [.005, .012] | .870 | −0.48 |
| | Oblique45 Upright | | .009 | [.005, .022] | .804 | −0.13 |
| | Oblique135 Upright | | .010 | [.004, .025] | .756 | −0.04 |

$\Delta R^2$ is the increase in in-sample $R^2$ when an upright orientation model (Horizontal, Vertical, Oblique45, or Oblique135) is added to the base models (Orientation Effects, Image Statistics, and Image Class). Values are means across subjects. 95% CIs are BCa bootstrap intervals (10,000 resamples). $\Delta R^2$ was tested two-sided against a condition-label permutation null, Benjamini–Hochberg FDR-corrected across all 28 tests (7 ROIs × 4 models). Hedges' g is computed against the mean of the permutation null. N is the number of subjects in whom the ROI was identified.

#### Supplementary Figure 4.

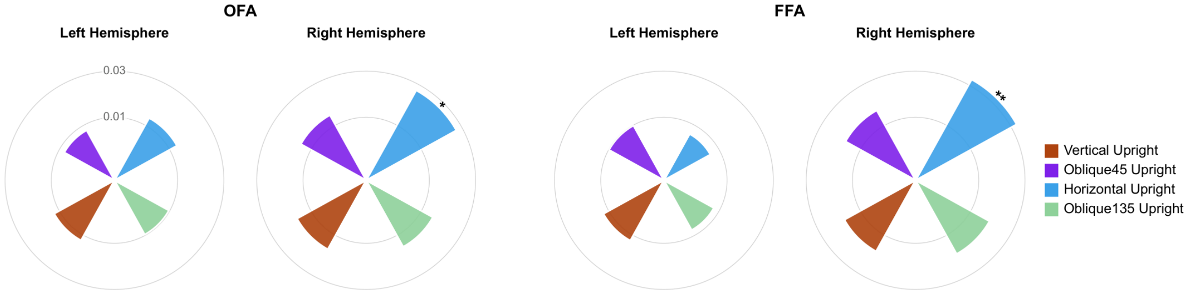


**Supplementary Figure 3. Hemisphere-specific incremental variance added by the upright orientation models.** Mean $\Delta R^2$ over the base models for the Horizontal Upright, Vertical Upright, Oblique45 Upright and Oblique135 Upright models in the left and right OFA and FFA. Wedge area is proportional to mean $\Delta R^2$. All plots share one scale. Rings mark $\Delta R^2 = .01$ and .03. Asterisks mark $\Delta R^2$ significantly different from chance (*pFDR < .05, **pFDR < .01, ***pFDR < .001; condition-label permutation test, BH-FDR-corrected across all 16 ROI × model tests).

### Supplementary Table 13. Hemisphere-specific incremental variance added by the upright orientation models.

#### a. Incremental variance ($\Delta R^2$) added by each upright orientation model in each hemisphere of OFA and FFA.

| ROI | Model | N | $\Delta R^2$ (mean) | 95% CI | pFDR ($\Delta R^2 \neq$ chance) | Hedges' g |
| --- | --- | --- | --- | --- | --- | --- |
| lOFA | Horizontal Upright | 18 | .013 | [.007, .026] | .292 | 0.19 |
| | Vertical Upright | | .012 | [.007, .018] | .292 | 0.22 |
| | Oblique45 Upright | | .008 | [.005, .013] | .627 | -0.11 |
| | Oblique135 Upright | | .010 | [.005, .018] | .454 | 0.04 |
| rOFA | Horizontal Upright | 19 | .027 | [.010, .064] | .013 | 0.29 |
| | Vertical Upright | | .016 | [.009, .030] | .292 | 0.19 |
| | Oblique45 Upright | | .014 | [.008, .023] | .304 | 0.16 |
| | Oblique135 Upright | | .015 | [.008, .030] | .292 | 0.15 |
| lFFA | Horizontal Upright | 19 | .007 | [.004, .012] | .749 | -0.22 |
| | Vertical Upright | | .012 | [.007, .020] | .292 | 0.19 |
| | Oblique45 Upright | | .010 | [.006, .016] | .454 | 0.08 |
| | Oblique135 Upright | | .008 | [.005, .013] | .627 | -0.10 |
| rFFA | Horizontal Upright | 19 | .033 | [.018, .067] | .003 | 0.43 |
| | Vertical Upright | | .017 | [.009, .033] | .292 | 0.22 |
| | Oblique45 Upright | | .016 | [.008, .032] | .292 | 0.20 |
| | Oblique135 Upright | | .018 | [.011, .030] | .292 | 0.33 |

#### b. Comparison of $\Delta R^2$ between the right and left hemispheres.

| ROI | Model | N | Mean R | Mean L | Mdiff (Right | 95% CI | t | df | pFDR (Right | Hedges' g |
| --- | --- | --- | --- | --- | --- | --- | --- | --- | --- | --- |

| | | | | | – Left) | | | | ≠ Left) | |
|---|---|---|---|---|---|---|---|---|---|---|
| OFA | Horizontal Upright | 18 | .028 | .013 | .015 | [-.012, .042] | 1.15 | 17 | .357 | 0.26 |
| | Vertical Upright | | .016 | .012 | .004 | [-.010, .018] | 0.62 | 17 | .544 | 0.14 |
| | Oblique45 Upright | | .012 | .008 | .004 | [-.003, .011] | 1.19 | 17 | .357 | 0.27 |
| | Oblique135 Upright | | .015 | .010 | .006 | [-.004, .015] | 1.21 | 17 | .357 | 0.27 |
| FFA | Horizontal Upright | 19 | .033 | .007 | .026 | [.005, .048] | 2.57 | 18 | .155 | 0.56 |
| | Vertical Upright | | .017 | .012 | .005 | [-.010, .019] | 0.68 | 18 | .544 | 0.15 |
| | Oblique45 Upright | | .016 | .010 | .006 | [-.004, .017] | 1.23 | 18 | .357 | 0.27 |
| | Oblique135 Upright | | .018 | .008 | .010 | [-.001, .021] | 1.86 | 18 | .316 | 0.41 |

$\Delta R^2$ is the increase in in-sample $R^2$ when an upright orientation model is added to the base models (see Methods). Values are means across subjects. In a, $\Delta R^2$ was tested against chance in each hemisphere ROI with two-sided permutation tests (16 tests, 4 ROIs × 4 models), with 95% BCa bootstrap CIs; Hedges’ g is computed against the mean of the permutation null. In b, $\Delta R^2$ was compared between hemispheres with two-sided paired t-tests (8 tests, 2 ROIs × 4 models); $M_{diff}$ is the mean paired difference (right minus left), with t-based 95% CIs (uncorrected), and Hedges’ g is computed on the paired difference. Tests are Benjamini–Hochberg FDR-corrected within each part. N is the number of subjects in whom the ROI was identified.

#### Supplementary Table 14. Change in $\Delta R^2$ along the ventral visual system for the upright orientation models.

| Model | N | Mean slope | 95% CI | pFDR (slope ≠ 0) | Hedges' g |
| --- | --- | --- | --- | --- | --- |
| Horizontal Upright | 18 | 0.0052 | [0.0022, 0.0100] | .005 | 0.60 |
| Vertical Upright | | −0.0026 | [−0.0075, −0.0001] | .156 | −0.32 |
| Oblique45 Upright | | 0.0005 | [−0.0015, 0.0051] | .951 | 0.07 |
| Oblique135 Upright | | −0.0001 | [−0.0028, 0.0013] | .953 | −0.02 |

Slope is the per-subject linear slope of $\Delta R^2$ across ROIs ordered along the ventral visual system (V1, V2, V4, LOC, OFA, and FFA), expressed as change in $\Delta R^2$ per hierarchy step (see Methods). Values are means across subjects. 95% CIs are BCa bootstrap intervals (10,000 resamples). Mean slopes were tested two-sided against a permutation null in which each subject's ROI-position labels were shuffled independently (10,000 permutations), Benjamini–Hochberg FDR-corrected across the four models. Hedges' g is computed against the mean of the permutation null. N is the number of subjects with data in all six ROIs.

#### Supplementary Figure 4. Upright orientation models centered on each orientation.

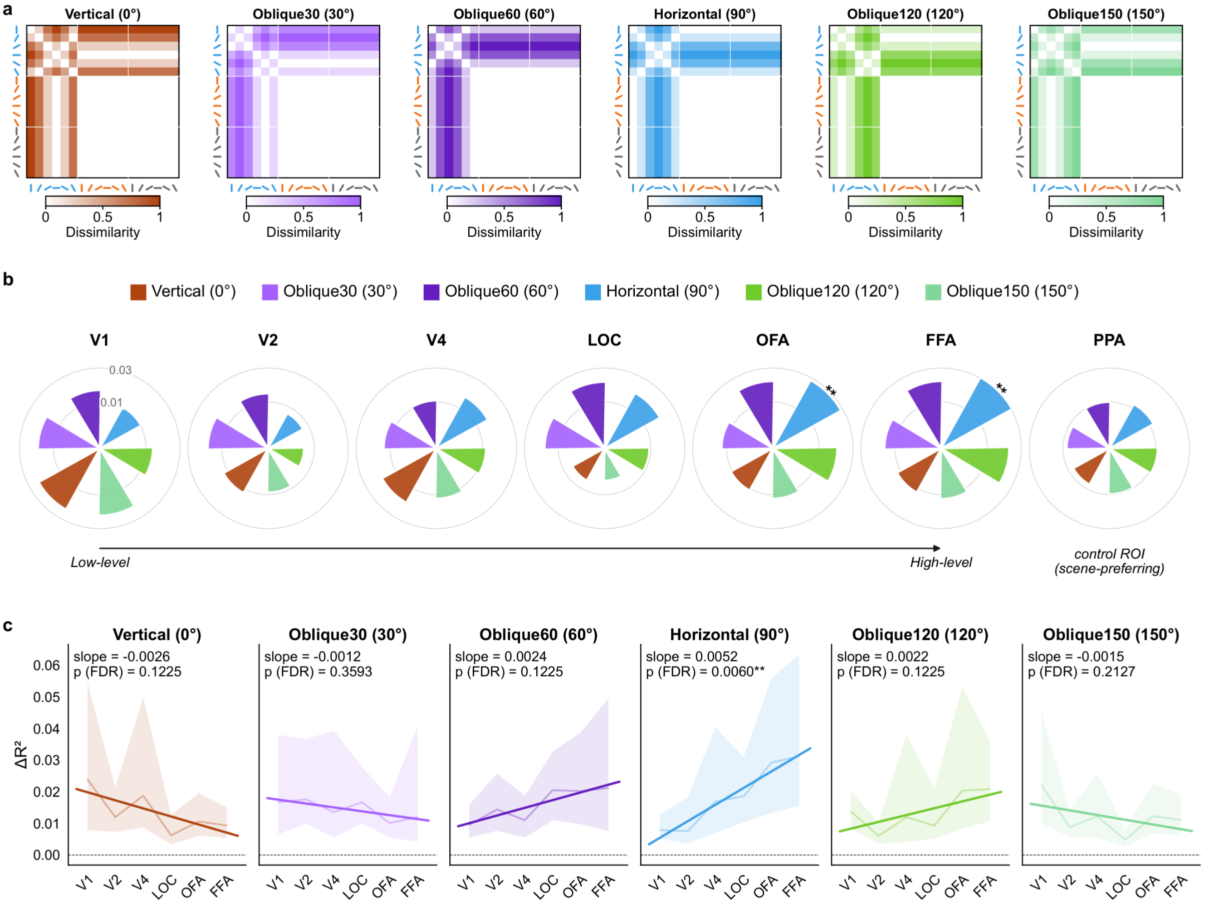

**Supplementary Figure 4. Upright orientation models centered on each stimulus orientation.** a Model RDMs centered on each of the six stimulus orientations, applied to upright faces only. b Mean $\Delta R^2$ over the base models for each model in each ROI. Wedge area is proportional to mean $\Delta R^2$. All plots share one scale. Rings mark $\Delta R^2 = .01$ and $.03$. Asterisks mark $\Delta R^2$ significantly different from chance (*pFDR < .05, **pFDR < .01, ***pFDR < .001; condition-label permutation test, BH-FDR-corrected across all 42 ROI × model tests). c Slopes of $\Delta R^2$ across the ventral visual system (V1 to FFA, $n = 18$). Thin lines show mean $\Delta R^2$, and shaded bands show 95% bootstrap confidence intervals across subjects. Straight lines show the mean of per-subject fits (ROI-order permutation test, BH-FDR-corrected across the six models).

#### Supplementary Table 15. Upright orientation models centered on each stimulus orientation.

##### a. Incremental variance ($\Delta R^2$) added by each model in each ROI.

| ROI | Model | N | $\Delta R^2$ (mean) | 95% CI | pFDR ($\Delta R^2 \neq$ chance) | Hedges' g |
| --- | --- | --- | --- | --- | --- | --- |
| V1 | Vertical Upright | 19 | .023 | [.008, .053] | .1318 | 0.21 |
| | Oblique30 Upright | | .018 | [.008, .038] | .2706 | 0.18 |
| | Oblique60 Upright | | .016 | [.008, .039] | .4078 | 0.12 |
| | Horizontal Upright | | .010 | [.006, .019] | .7391 | −0.14 |
| | Oblique120 Upright | | .013 | [.008, .019] | .6246 | 0.06 |
| | Oblique150 Upright | | .021 | [.010, .044] | .1699 | 0.24 |
| V2 | Vertical Upright | 19 | .012 | [.008, .022] | .4814 | 0.15 |
| | Oblique30 Upright | | .017 | [.009, .035] | .1568 | 0.27 |
| | Oblique60 Upright | | .014 | [.008, .025] | .2706 | 0.22 |
| | Horizontal Upright | | .007 | [.004, .019] | .8406 | −0.18 |
| | Oblique120 Upright | | .006 | [.004, .010] | .9202 | −0.55 |
| | Oblique150 Upright | | .009 | [.006, .014] | .7200 | −0.09 |
| V4 | Vertical Upright | 19 | .018 | [.008, .045] | .2313 | 0.18 |
| | Oblique30 Upright | | .013 | [.005, .036] | .6108 | 0.05 |
| | Oblique60 Upright | | .011 | [.005, .018] | .7198 | −0.05 |
| | Horizontal Upright | | .016 | [.007, .040] | .2915 | 0.14 |

| | | | | | | |
|---|---|---|---|---|---|---|
| | Oblique120 Upright | | .011 | [.004, .036] | .6653 | 0.00 |
| | Oblique150 Upright | | .012 | [.006, .025] | .6561 | 0.01 |
| LOC | Vertical Upright | 18 | .006 | [.003, .013] | .9202 | −0.46 |
| | Oblique30 Upright | | .017 | [.010, .028] | .2597 | 0.30 |
| | Oblique60 Upright | | .021 | [.012, .034] | .1318 | 0.39 |
| | Horizontal Upright | | .019 | [.010, .030] | .1699 | 0.33 |
| | Oblique120 Upright | | .009 | [.005, .021] | .7358 | −0.10 |
| | Oblique150 Upright | | .005 | [.003, .008] | .9602 | −1.00 |
| OFA | Vertical Upright | 19 | .011 | [.006, .020] | .7038 | −0.02 |
| | Oblique30 Upright | | .012 | [.007, .021] | .6162 | 0.07 |
| | Oblique60 Upright | | .021 | [.011, .040] | .1018 | 0.32 |
| | Horizontal Upright | | .028 | [.014, .056] | .0042 | 0.37 |
| | Oblique120 Upright | | .019 | [.008, .050] | .1316 | 0.20 |
| | Oblique150 Upright | | .012 | [.006, .021] | .6246 | 0.05 |
| FFA | Vertical Upright | 19 | .012 | [.007, .020] | .5317 | 0.12 |
| | Oblique30 Upright | | .015 | [.006, .040] | .2706 | 0.15 |
| | Oblique60 Upright | | .021 | [.008, .047] | .1100 | 0.26 |
| | Horizontal Upright | | .031 | [.016, .062] | .0042 | 0.42 |
| | Oblique120 Upright | | .022 | [.012, .035] | .1018 | 0.42 |
| | Oblique150 Upright | | .012 | [.007, .020] | .5317 | 0.13 |
| PPA | Vertical Upright | 17 | .008 | [.005, .012] | .8653 | −0.48 |
| | Oblique30 Upright | | .008 | [.005, .017] | .8406 | −0.23 |
| | Oblique60 Upright | | .010 | [.005, .021] | .7358 | −0.08 |
| | Horizontal Upright | | .012 | [.007, .021] | .6306 | 0.04 |

| | | | | | | |
|---|---|---|---|---|---|---|
| | Oblique120 Upright | | .011 | [.005, .027] | .7038 | −0.02 |
| | Oblique150 Upright | | .010 | [.005, .017] | .7358 | −0.12 |

**b. Comparison of $\Delta R^2$ between Horizontal Upright and each control model.**

| ROI | Model 1 | Model 2 | N | Mdiff (Model 1 − Model 2) | 95% CI | pFDR (Model 1 ≠ Model 2) | Hedges' g |
|---|---|---|---|---|---|---|---|
| V1 | Horizontal Upright | Vertical Upright | 19 | −.012 | [−.042, .005] | .1216 | −0.24 |
| | | Oblique30 Upright | | −.007 | [−.025, .003] | .3526 | −0.23 |
| | | Oblique60 Upright | | −.005 | [−.019, .001] | .3253 | −0.26 |
| | | Oblique120 Upright | | −.003 | [−.010, .007] | .6767 | −0.14 |
| | | Oblique150 Upright | | −.011 | [−.034, .003] | .1756 | −0.26 |
| V2 | Horizontal Upright | Vertical Upright | 19 | −.005 | [−.012, .003] | .4931 | −0.26 |
| | | Oblique30 Upright | | −.009 | [−.026, −.002] | .1216 | −0.36 |
| | | Oblique60 Upright | | −.007 | [−.016, −.002] | .1216 | −0.43 |
| | | Oblique120 Upright | | .001 | [−.002, .007] | .7689 | 0.14 |
| | | Oblique150 Upright | | −.002 | [−.007, .006] | .7735 | −0.11 |

| | | | | | | | |
|---|---|---|---|---|---|---|---|
| V4 | Horizontal Upright | Vertical Upright | 19 | −.002 | [−.026, .016] | .7736 | −0.03 |
| | | Oblique30 Upright | | .003 | [−.016, .023] | .6972 | 0.07 |
| | | Oblique60 Upright | | .006 | [−.001, .024] | .2813 | 0.22 |
| | | Oblique120 Upright | | .005 | [.002, .010] | .3636 | 0.49 |
| | | Oblique150 Upright | | .004 | [−.005, .016] | .6200 | 0.18 |
| LOC | Horizontal Upright | Vertical Upright | 18 | .012 | [.002, .025] | .1063 | 0.45 |
| | | Oblique30 Upright | | .002 | [−.011, .012] | .7736 | 0.07 |
| | | Oblique60 Upright | | −.002 | [−.010, .013] | .7511 | −0.08 |
| | | Oblique120 Upright | | .009 | [.003, .017] | .0801 | 0.57 |
| | | Oblique150 Upright | | .014 | [.005, .025] | .0801 | 0.57 |
| OFA | Horizontal Upright | Vertical Upright | 19 | .018 | [.001, .047] | .0198 | 0.35 |
| | | Oblique30 Upright | | .016 | [.001, .046] | .0198 | 0.33 |
| | | Oblique60 Upright | | .007 | [−.004, .029] | .0986 | 0.20 |
| | | Oblique120 Upright | | .009 | [.001, .023] | .0680 | 0.35 |

| | | | | | | | |
|---|---|---|---|---|---|---|---|
| | | Oblique150 Upright | | .016 | [.002, .038] | .0198 | 0.40 |
| FFA | Horizontal Upright | Vertical Upright | 19 | .019 | [.002, .052] | .0245 | 0.34 |
| | | Oblique30 Upright | | .016 | [−.006, .045] | .0572 | 0.27 |
| | | Oblique60 Upright | | .010 | [−.010, .025] | .0801 | 0.24 |
| | | Oblique120 Upright | | .009 | [−.001, .027] | .0821 | 0.28 |
| | | Oblique150 Upright | | .019 | [.003, .051] | .0245 | 0.35 |
| PPA | Horizontal Upright | Vertical Upright | 17 | .004 | [−.001, .013] | .6767 | 0.25 |
| | | Oblique30 Upright | | .003 | [−.001, .009] | .6972 | 0.30 |
| | | Oblique60 Upright | | .002 | [−.004, .006] | .7511 | 0.16 |
| | | Oblique120 Upright | | .001 | [−.011, .009] | .7989 | 0.05 |
| | | Oblique150 Upright | | .002 | [−.005, .013] | .7735 | 0.11 |

c. Change in $\Delta R^2$ along the ventral visual system for each model.

| Model | N | Mean slope | 95% CI | pFDR (slope ≠ 0) | Hedges' g |
|---|---|---|---|---|---|
| Vertical Upright | 18 | −0.0026 | [−0.0074, −0.00005] | .1225 | −0.33 |
| Oblique30 Upright | | −0.0012 | [−0.0040, 0.0018] | .3593 | −0.19 |

| | | | | | |
|---|---|---|---|---|---|
| Oblique60 Upright | | 0.0024 | [0.0004, 0.0067] | .1225 | 0.37 |
| Horizontal Upright | | 0.0052 | [0.0022, 0.0101] | .0060 | 0.59 |
| Oblique120 Upright | | 0.0022 | [−0.0001, 0.0048] | .1225 | 0.37 |
| Oblique150 Upright | | −0.0015 | [−0.0054, 0.0003] | .2127 | −0.26 |

d. Comparison of $\Delta R^2$ slopes across the ventral visual system between Horizontal Upright and each control model.

| Model 1 | Model 2 | N | Δ slope (Model 1 − Model 2) | 95% CI | pFDR (Model 1 ≠ Model 2) | Hedges' g |
|---|---|---|---|---|---|---|
| Horizontal Upright | Vertical Upright | 18 | 0.0078 | [0.0031, 0.0163] | .0015 | 0.54 |
| | Oblique30 Upright | | 0.0065 | [0.0020, 0.0137] | .0052 | 0.50 |
| | Oblique60 Upright | | 0.0028 | [−0.0007, 0.0066] | .0478 | 0.33 |
| | Oblique120 Upright | | 0.0031 | [0.0014, 0.0060] | .0052 | 0.61 |
| | Oblique150 Upright | | 0.0067 | [0.0029, 0.0131] | .0015 | 0.60 |

$\Delta R^2$ is the increase in in-sample $R^2$ when an upright orientation model is added to the base models (see Methods). Control models were centered on each stimulus orientation (Vertical Upright, 0°; Oblique30 Upright, 30°; Oblique60 Upright, 60°; Oblique120 Upright, 120°; Oblique150 Upright, 150°). Values are means across subjects, with 95% BCa bootstrap CIs. All tests are two-sided permutation tests, Benjamini–Hochberg FDR-corrected within each part. In a, $\Delta R^2$ was tested against chance (42 tests, 7 ROIs × 6 models). In b, $\Delta R^2$ differences (Horizontal Upright minus each control model) were tested in each ROI (35 tests). In c, hierarchy slopes (V1, V2, V4, LOC, OFA and FFA) were tested against zero (6 tests). In d, slope differences (Horizontal Upright minus each control model) were tested (5 tests). Hedges’ g is computed against the mean of the permutation null. N is the number of subjects with the ROI identified (a, b) or with all six hierarchy ROIs (c, d).

#### Supplementary Figure 5.

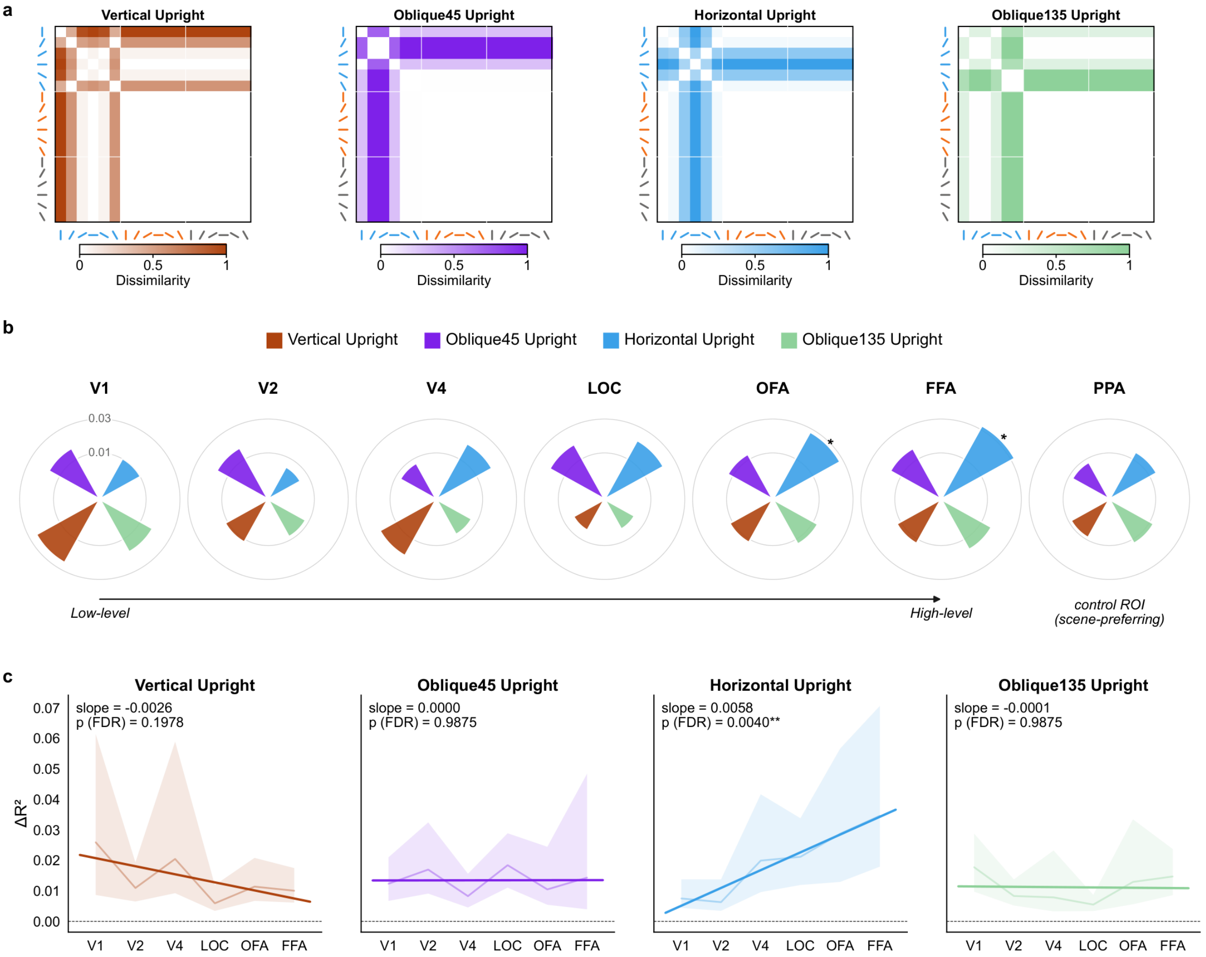


**Supplementary Figure 5. Upright orientation models with narrow ($\cos^4$) tuning.** a Model RDMs for Horizontal Upright, Vertical Upright, Oblique45 Upright and Oblique135 Upright. With $\cos^4$ tuning, all four models make distinct predictions within upright faces. b Mean $\Delta R^2$ over the base models for each model in each ROI. Wedge area is proportional to mean $\Delta R^2$. All plots share one scale. Rings mark $\Delta R^2 = .01$ and .03. Asterisks mark $\Delta R^2$ significantly different from chance (*pFDR < .05, **pFDR < .01, ***pFDR < .001; condition-label permutation test, BH-FDR-corrected across all 28 ROI × model tests). c Slopes of $\Delta R^2$ across the ventral visual system (V1 to FFA, n = 18). Thin lines show mean $\Delta R^2$, and shaded bands show 95% bootstrap confidence intervals across subjects. Straight lines show the mean of per-subject fits (ROI-order permutation test, BH-FDR-corrected across the four models).

#### Supplementary Table 16. Upright orientation models with narrow ($\cos^4$) tuning.

##### a. Incremental variance ($\Delta R^2$) added by each model in each ROI.

| ROI | Model | N | $\Delta R^2$ (mean) | 95% CI | pFDR ($\Delta R^2 \neq$ chance) | Hedges' g |
| --- | --- | --- | --- | --- | --- | --- |
| V1 | Horizontal Upright | 19 | .010 | [.006, .020] | .9554 | −0.24 |

| | | | | | | |
|---|---|---|---|---|---|---|
| | Vertical Upright | | .025 | [.008, .058] | .2884 | 0.20 |
| | Oblique45 Upright | | .016 | [.009, .028] | .6320 | 0.10 |
| | Oblique135 Upright | | .017 | [.009, .028] | .4986 | 0.16 |
| V2 | Horizontal Upright | 19 | .006 | [.004, .014] | .9554 | −0.48 |
| | Vertical Upright | | .011 | [.007, .019] | .7408 | 0.01 |
| | Oblique45 Upright | | .016 | [.009, .031] | .3436 | 0.21 |
| | Oblique135 Upright | | .009 | [.005, .013] | .9554 | −0.24 |
| V4 | Horizontal Upright | 19 | .019 | [.009, .042] | .3440 | 0.18 |
| | Vertical Upright | | .020 | [.009, .054] | .3436 | 0.16 |
| | Oblique45 Upright | | .008 | [.004, .015] | .9554 | −0.41 |
| | Oblique135 Upright | | .008 | [.003, .021] | .9554 | −0.30 |
| LOC | Horizontal Upright | 18 | .021 | [.012, .034] | .2884 | 0.35 |
| | Vertical Upright | | .006 | [.003, .012] | .9554 | −0.74 |
| | Oblique45 Upright | | .018 | [.011, .029] | .3436 | 0.32 |

| | | | | | | |
|---|---|---|---|---|---|---|
| | Oblique135 Upright | | .005 | [.003, .009] | .9554 | −1.10 |
| OFA | Horizontal Upright | 19 | .028 | [.013, .055] | .0154 | 0.33 |
| | Vertical Upright | | .011 | [.007, .021] | .8697 | −0.07 |
| | Oblique45 Upright | | .012 | [.006, .026] | .7408 | 0.01 |
| | Oblique135 Upright | | .012 | [.006, .032] | .7408 | 0.00 |
| FFA | Horizontal Upright | 19 | .033 | [.017, .067] | .0154 | 0.41 |
| | Vertical Upright | | .012 | [.007, .021] | .7408 | 0.05 |
| | Oblique45 Upright | | .016 | [.006, .047] | .4480 | 0.12 |
| | Oblique135 Upright | | .015 | [.010, .024] | .4480 | 0.26 |
| PPA | Horizontal Upright | 17 | .014 | [.008, .023] | .7408 | 0.05 |
| | Vertical Upright | | .009 | [.006, .013] | .9554 | −0.55 |
| | Oblique45 Upright | | .008 | [.004, .020] | .9554 | −0.28 |
| | Oblique135 Upright | | .012 | [.005, .030] | .7785 | −0.02 |

**b. Comparison of $\Delta R^2$ between Horizontal Upright and each control model.**

| ROI | Model 1 | Model 2 | N | Mdiff (Model 1 − Model 2) | 95% CI | pFDR (Model 1 ≠ Model 2) | Hedges' g |
| --- | --- | --- | --- | --- | --- | --- | --- |
| V1 | Horizontal Upright | Vertical Upright | 19 | −.014 | [−.049, .004] | .1190 | −0.24 |
| | | Oblique45 Upright | | −.006 | [−.015, .002] | .5111 | −0.30 |
| | | Oblique135 Upright | | −.007 | [−.020, .005] | .4177 | −0.24 |
| V2 | Horizontal Upright | Vertical Upright | 19 | −.005 | [−.012, .001] | .5111 | −0.30 |
| | | Oblique45 Upright | | −.010 | [−.025, −.003] | .1239 | −0.43 |
| | | Oblique135 Upright | | −.002 | [−.007, .002] | .7185 | −0.21 |
| V4 | Horizontal Upright | Vertical Upright | 19 | −.001 | [−.030, .018] | .9229 | −0.01 |
| | | Oblique45 Upright | | .011 | [−.001, .033] | .1239 | 0.29 |
| | | Oblique135 Upright | | .011 | [.004, .024] | .1239 | 0.49 |
| LOC | Horizontal Upright | Vertical Upright | 18 | .015 | [.004, .027] | .0635 | 0.55 |
| | | Oblique45 Upright | | .003 | [−.010, .015] | .7185 | 0.08 |
| | | Oblique135 Upright | | .016 | [.006, .027] | .0525 | 0.62 |

| | | | | | | | |
|---|---|---|---|---|---|---|---|
| OFA | Horizontal Upright | Vertical Upright | 19 | .016 | [−.0004, .048] | .0304 | 0.32 |
| | | Oblique45 Upright | | .015 | [.00001, .045] | .0304 | 0.31 |
| | | Oblique135 Upright | | .015 | [.005, .035] | .0304 | 0.44 |
| FFA | Horizontal Upright | Vertical Upright | 19 | .021 | [.003, .055] | .0304 | 0.36 |
| | | Oblique45 Upright | | .017 | [−.006, .047] | .0497 | 0.28 |
| | | Oblique135 Upright | | .018 | [.002, .054] | .0496 | 0.33 |
| PPA | Horizontal Upright | Vertical Upright | 17 | .005 | [−.001, .016] | .6088 | 0.27 |
| | | Oblique45 Upright | | .005 | [−.0003, .011] | .5113 | 0.40 |
| | | Oblique135 Upright | | .002 | [−.013, .013] | .8255 | 0.05 |

**c. Change in $\Delta R^2$ along the ventral visual system for each model.**

| Model | N | Mean slope | 95% CI | pFDR (slope ≠ 0) | Hedges' g |
|---|---|---|---|---|---|
| Horizontal Upright | 18 | 0.0058 | [0.0026, 0.0109] | .0040 | 0.63 |
| Vertical Upright | | −0.0026 | [−0.0077, 0.0001] | .1978 | −0.31 |
| Oblique45 Upright | | 0.00002 | [−0.0023, 0.0036] | .9875 | 0.00 |
| Oblique135 Upright | | −0.0001 | [−0.0023, 0.0012] | .9875 | −0.03 |

**d. Comparison of $\Delta R^2$ slopes across the ventral visual system between Horizontal Upright and each control model.**

| Model 1 | Model 2 | N | $\Delta$ slope (Model 1 − Model 2) | 95% CI | pFDR (Model 1 ≠ Model 2) | Hedges' g |
|---|---|---|---|---|---|---|
| Horizontal Upright | Vertical Upright | 18 | 0.0085 | [0.0035, 0.0160] | .0012 | 0.60 |
| | Oblique45 Upright | | 0.0058 | [0.0015, 0.0122] | .0064 | 0.48 |
| | Oblique135 Upright | | 0.0059 | [0.0030, 0.0109] | .0012 | 0.68 |

$\Delta R^2$ is the increase in in-sample $R^2$ when a $\cos^4$-tuned upright orientation model is added to the base models (see Methods). Values are means across subjects, with 95% BCa bootstrap CIs. All tests are two-sided permutation tests, Benjamini–Hochberg FDR-corrected within each part. In a, $\Delta R^2$ was tested against chance (28 tests, 7 ROIs × 4 models). In b, $\Delta R^2$ differences (Horizontal Upright minus each other model) were tested in each ROI (21 tests). In c, hierarchy slopes (V1, V2, V4, LOC, OFA, and FFA) were tested against zero (4 tests). In d, slope differences (Horizontal Upright minus each other model) were tested (3 tests). Hedges' g is computed against the mean of the permutation null. N is the number of subjects with the ROI identified (a, b) or with all six hierarchy ROIs (c, d).

#### Supplementary Figure 6.

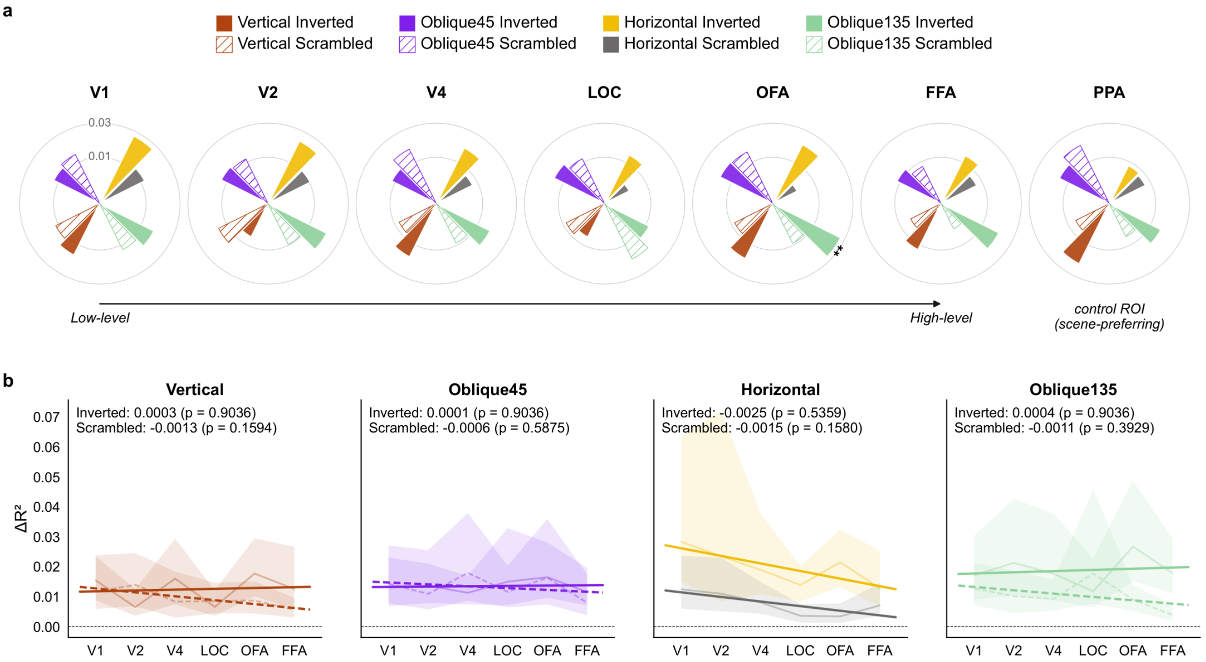



**Supplementary Figure 6. Orientation models within inverted faces and scrambled images.** a Mean $\Delta R^2$ over the base models for the Horizontal, Vertical, Oblique45 and Oblique135 models, applied to inverted faces and to scrambled images, in each ROI. For each orientation, the inverted (solid) and scrambled (hatched) wedges sit side by side. Wedge area is proportional to mean $\Delta R^2$. All plots share one scale. Rings mark $\Delta R^2 = .01$ and $.03$. Asterisks mark $\Delta R^2$ significantly different from chance (*$pFDR < .05$, **$pFDR < .01$, ***$pFDR < .001$; condition-label permutation test, BH-FDR-corrected across the 28 ROI × model tests within each category). b Slopes of $\Delta R^2$ across the ventral visual system (V1 to FFA, $n = 18$) for each orientation model, inverted (solid lines) and scrambled (dashed lines) shown together. Thin lines show mean $\Delta R^2$, and shaded bands show 95% bootstrap confidence intervals across subjects. Straight lines show the mean of per-subject fits. Values give the mean slope and its pFDR for each category (ROI-order permutation test, BH-FDR-corrected across the four models within each category).

#### Supplementary Table 17. Orientation models for inverted and scrambled faces.

##### a. Incremental variance ($\Delta R^2$) added by each model in each ROI.

| Stimulus type | ROI | Model | N | $\Delta R^2$ (mean) | 95% CI | pFDR ($\Delta R^2 \neq$ chance) | Hedges' g |
| --- | --- | --- | --- | --- | --- | --- | --- |
| Inverted | V1 | Horizontal Inverted | 19 | .027 | [.014, .063] | .0579 | 0.31 |
| | | Vertical Inverted | | .016 | [.009, .023] | .2768 | 0.20 |
| | | Oblique45 Inverted | | .013 | [.006, .022] | .4533 | 0.02 |
| | | Oblique135 Inverted | | .017 | [.010, .030] | .2401 | 0.22 |
| | V2 | Horizontal Inverted | 19 | .023 | [.009, .071] | .0579 | 0.23 |
| | | Vertical Inverted | | .007 | [.004, .013] | .8647 | −0.37 |
| | | Oblique45 Inverted | | .013 | [.007, .020] | .2663 | 0.21 |
| | | Oblique135 Inverted | | .020 | [.010, .041] | .0636 | 0.31 |
| | V4 | Horizontal Inverted | 19 | .018 | [.011, .037] | .1876 | 0.26 |

| | | | | | | | |
|---|---|---|---|---|---|---|---|
| | | Vertical Inverted | | .017 | [.008, .029] | .2328 | 0.22 |
| | | Oblique45 Inverted | | .012 | [.008, .017] | .4533 | 0.04 |
| | | Oblique135 Inverted | | .017 | [.009, .036] | .2278 | 0.20 |
| | LOC | Horizontal Inverted | 18 | .014 | [.009, .021] | .2768 | 0.22 |
| | | Vertical Inverted | | .007 | [.004, .012] | .8647 | −0.45 |
| | | Oblique45 Inverted | | .015 | [.007, .034] | .2663 | 0.16 |
| | | Oblique135 Inverted | | .012 | [.006, .022] | .4313 | 0.06 |
| | OFA | Horizontal Inverted | 19 | .020 | [.013, .031] | .0636 | 0.43 |
| | | Vertical Inverted | | .018 | [.011, .029] | .1498 | 0.32 |
| | | Oblique45 Inverted | | .016 | [.010, .028] | .1876 | 0.28 |
| | | Oblique135 Inverted | | .027 | [.016, .049] | .0028 | 0.46 |
| | FFA | Horizontal Inverted | 19 | .014 | [.008, .025] | .2663 | 0.19 |
| | | Vertical Inverted | | .012 | [.006, .026] | .2882 | 0.12 |
| | | Oblique45 Inverted | | .012 | [.007, .019] | .3740 | 0.12 |

| | | | | | | | |
|---|---|---|---|---|---|---|---|
| | | Oblique135 Inverted | | .020 | [.012, .031] | .0636 | 0.46 |
| | PPA | Horizontal Inverted | 17 | .009 | [.005, .013] | .7999 | −0.30 |
| | | Vertical Inverted | | .021 | [.010, .051] | .0636 | 0.27 |
| | | Oblique45 Inverted | | .015 | [.009, .022] | .2758 | 0.25 |
| | | Oblique135 Inverted | | .016 | [.008, .029] | .2663 | 0.19 |
| Scrambled | V1 | Horizontal Scrambled | 19 | .012 | [.006, .023] | .9981 | −0.02 |
| | | Vertical Scrambled | | .011 | [.006, .023] | .9981 | −0.05 |
| | | Oblique45 Scrambled | | .014 | [.008, .026] | .9981 | 0.09 |
| | | Oblique135 Scrambled | | .012 | [.007, .021] | .9981 | 0.00 |
| | V2 | Horizontal Scrambled | 19 | .010 | [.005, .021] | .9981 | 0.03 |
| | | Vertical Scrambled | | .014 | [.007, .024] | .5398 | 0.23 |
| | | Oblique45 Scrambled | | .012 | [.007, .026] | .9981 | 0.10 |
| | | Oblique135 Scrambled | | .010 | [.004, .018] | .9981 | −0.01 |
| | V4 | Horizontal Scrambled | 19 | .008 | [.004, .015] | .9981 | −0.32 |

| | | | | | | | |
|---|---|---|---|---|---|---|---|
| | | Vertical Scrambled | | .008 | [.003, .018] | .9981 | −0.21 |
| | | Oblique45 Scrambled | | .017 | [.008, .037] | .5398 | 0.20 |
| | | Oblique135 Scrambled | | .009 | [.005, .015] | .9981 | −0.21 |
| | LOC | Horizontal Scrambled | 18 | .004 | [.001, .008] | .9981 | −1.04 |
| | | Vertical Scrambled | | .009 | [.005, .015] | .9981 | −0.20 |
| | | Oblique45 Scrambled | | .012 | [.006, .020] | .9981 | 0.06 |
| | | Oblique135 Scrambled | | .018 | [.008, .049] | .5398 | 0.19 |
| | OFA | Horizontal Scrambled | 19 | .004 | [.001, .007] | .9981 | −1.14 |
| | | Vertical Scrambled | | .008 | [.004, .015] | .9981 | −0.21 |
| | | Oblique45 Scrambled | | .015 | [.007, .034] | .5398 | 0.16 |
| | | Oblique135 Scrambled | | .009 | [.006, .014] | .9981 | −0.17 |
| | FFA | Horizontal Scrambled | 19 | .008 | [.004, .015] | .9981 | −0.22 |
| | | Vertical Scrambled | | .005 | [.003, .009] | .9981 | −0.63 |
| | | Oblique45 Scrambled | | .008 | [.004, .016] | .9981 | −0.14 |

| | | | | | | | |
|---|---|---|---|---|---|---|---|
| | | Oblique135 Scrambled | | .004 | [.002, .007] | .9981 | −1.08 |
| | PPA | Horizontal Scrambled | 17 | .008 | [.004, .018] | .9981 | −0.27 |
| | | Vertical Scrambled | | .007 | [.003, .013] | .9981 | −0.43 |
| | | Oblique45 Scrambled | | .020 | [.010, .040] | .5398 | 0.27 |
| | | Oblique135 Scrambled | | .006 | [.003, .011] | .9981 | −0.59 |

**b. Comparison of $\Delta R^2$ between Horizontal Inverted or Horizontal Scrambled and each of its control models.**

| Stimulus type | ROI | Model 1 | Model 2 | N | Mdiff (Model 1 − Model 2) | 95% CI | pFDR (Model 1 ≠ Model 2) | Hedges' g |
|---|---|---|---|---|---|---|---|---|
| Inverted | V1 | Horizontal Inverted | Vertical Inverted | 19 | .011 | [−.003, .040] | .2730 | 0.25 |
| | | | Oblique45 Inverted | | .014 | [.001, .049] | .1543 | 0.29 |
| | | | Oblique135 Inverted | | .010 | [−.006, .040] | .2730 | 0.19 |
| | V2 | Horizontal Inverted | Vertical Inverted | 19 | .016 | [.001, .066] | .1543 | 0.28 |
| | | | Oblique45 Inverted | | .010 | [−.004, .051] | .1543 | 0.18 |
| | | | Oblique135 Inverted | | .003 | [−.008, .025] | .7426 | 0.08 |

| | | | | | | | | |
|---|---|---|---|---|---|---|---|---|
| | V4 | Horizontal Inverted | Vertical Inverted | 19 | .002 | [−.012, .021] | .8389 | 0.04 |
| | | | Oblique45 Inverted | | .006 | [−.003, .024] | .3547 | 0.22 |
| | | | Oblique135 Inverted | | .001 | [−.018, .017] | .8389 | 0.03 |
| | LOC | Horizontal Inverted | Vertical Inverted | 18 | .007 | [.002, .014] | .3547 | 0.49 |
| | | | Oblique45 Inverted | | −.001 | [−.014, .007] | .8389 | −0.05 |
| | | | Oblique135 Inverted | | .002 | [−.005, .010] | .8157 | 0.11 |
| | OFA | Horizontal Inverted | Vertical Inverted | 19 | .003 | [−.007, .015] | .8157 | 0.10 |
| | | | Oblique45 Inverted | | .004 | [−.007, .014] | .5887 | 0.15 |
| | | | Oblique135 Inverted | | −.007 | [−.025, .004] | .3547 | −0.20 |
| | FFA | Horizontal Inverted | Vertical Inverted | 19 | .001 | [−.006, .007] | .8389 | 0.07 |
| | | | Oblique45 Inverted | | .002 | [−.004, .009] | .8157 | 0.12 |
| | | | Oblique135 Inverted | | −.006 | [−.014, .001] | .3547 | −0.36 |
| | PPA | Horizontal Inverted | Vertical Inverted | 17 | −.013 | [−.039, −.001] | .1543 | −0.32 |
| | | | Oblique45 Inverted | | −.006 | [−.012, −.001] | .3547 | −0.50 |

| | | | | | | | | |
|---|---|---|---|---|---|---|---|---|
| | | | Oblique135 Inverted | | −.007 | [−.019, .002] | .3547 | −0.30 |
| Scrambled | V1 | Horizontal Scrambled | Vertical Scrambled | 19 | .001 | [−.007, .010] | .9686 | 0.03 |
| | | | Oblique45 Scrambled | | −.002 | [−.014, .009] | .9686 | −0.08 |
| | | | Oblique135 Scrambled | | −.0004 | [−.009, .010] | .9686 | −0.02 |
| | V2 | Horizontal Scrambled | Vertical Scrambled | 19 | −.004 | [−.013, .005] | .8710 | −0.18 |
| | | | Oblique45 Scrambled | | −.001 | [−.014, .008] | .9686 | −0.05 |
| | | | Oblique135 Scrambled | | .001 | [−.007, .006] | .9686 | 0.05 |
| | V4 | Horizontal Scrambled | Vertical Scrambled | 19 | −.0002 | [−.009, .007] | .9686 | −0.01 |
| | | | Oblique45 Scrambled | | −.009 | [−.028, .0002] | .3239 | −0.30 |
| | | | Oblique135 Scrambled | | −.001 | [−.007, .005] | .9686 | −0.09 |
| | LOC | Horizontal Scrambled | Vertical Scrambled | 18 | −.005 | [−.012, .001] | .8710 | −0.33 |
| | | | Oblique45 Scrambled | | −.008 | [−.018, −.001] | .4792 | −0.42 |
| | | | Oblique135 Scrambled | | −.014 | [−.044, −.003] | .0913 | −0.36 |
| | OFA | Horizontal Scrambled | Vertical Scrambled | 19 | −.005 | [−.012, −.0002] | .8710 | −0.36 |

| | | | | | | | | |
|---|---|---|---|---|---|---|---|---|
| | | | Oblique45 Scrambled | | −.012 | [−.029, −.003] | .0913 | −0.44 |
| | | | Oblique135 Scrambled | | −.006 | [−.010, −.002] | .6632 | −0.62 |
| | FFA | Horizontal Scrambled | Vertical Scrambled | 19 | .002 | [−.003, .010] | .9686 | 0.14 |
| | | | Oblique45 Scrambled | | −.0005 | [−.006, .005] | .9686 | −0.05 |
| | | | Oblique135 Scrambled | | .004 | [−.0001, .011] | .8710 | 0.31 |
| | PPA | Horizontal Scrambled | Vertical Scrambled | 17 | .001 | [−.007, .011] | .9686 | 0.05 |
| | | | Oblique45 Scrambled | | −.012 | [−.026, −.004] | .1386 | −0.50 |
| | | | Oblique135 Scrambled | | .001 | [−.005, .011] | .9686 | 0.07 |

c. Change in $\Delta R^2$ along the ventral visual system for each model.

| Stimulus type | Model | N | Mean slope | 95% CI | pFDR (slope ≠ 0) | Hedges' g |
|---|---|---|---|---|---|---|
| Inverted | Horizontal Inverted | 18 | −0.0025 | [−0.0110, 0.0007] | .5359 | −0.21 |
| | Vertical Inverted | | 0.0003 | [−0.0013, 0.0022] | .9036 | 0.07 |
| | Oblique45 Inverted | | 0.0001 | [−0.0016, 0.0017] | .9036 | 0.03 |
| | Oblique135 Inverted | | 0.0004 | [−0.0020, 0.0024] | .9036 | 0.08 |
| Scrambled | Horizontal Scrambled | 18 | −0.0015 | [−0.0037, 0.00001] | .1580 | −0.37 |

| | | | | | | |
|---|---|---|---|---|---|---|
| | Vertical Scrambled | | −0.0013 | [−0.0026, 0.00005] | .1594 | −0.42 |
| | Oblique45 Scrambled | | −0.0006 | [−0.0026, 0.0013] | .5875 | −0.14 |
| | Oblique135 Scrambled | | −0.0011 | [−0.0027, 0.0002] | .3929 | −0.33 |

**d. Comparison of $\Delta R^2$ slopes across the ventral visual system between Horizontal Inverted or Horizontal Scrambled and each of its control models.**

| Stimulus Type | Model 1 | Model 2 | N | Δ slope (Model 1 − Model 2) | 95% CI | pFDR (Model 1 ≠ Model 2) | Hedges' g |
|---|---|---|---|---|---|---|---|
| Inverted | Horizontal Inverted | Vertical Inverted | 18 | −0.0028 | [−0.0105, 0.0003] | .1738 | −0.26 |
| | | Oblique45 Inverted | | −0.0026 | [−0.0136, 0.0006] | .1738 | −0.22 |
| | | Oblique135 Inverted | | −0.0029 | [−0.0084, 0.0001] | .1738 | −0.32 |
| Scrambled | Horizontal Scrambled | Vertical Scrambled | 18 | −0.0002 | [−0.0024, 0.0015] | .8094 | −0.05 |
| | | Oblique45 Scrambled | | −0.0009 | [−0.0032, 0.0015] | .8094 | −0.16 |
| | | Oblique135 Scrambled | | −0.0004 | [−0.0025, 0.0017] | .8094 | −0.09 |

$\Delta R^2$ is the increase in in-sample $R^2$ when an orientation model is added to the base models. For inverted and scrambled faces separately, models were centered on horizontal, vertical, 45° and 135°, built in the same way as the upright orientation models. Values are means across subjects, with 95% BCa bootstrap CIs. All tests are two-sided permutation tests, Benjamini–Hochberg FDR-corrected within each part and stimulus type. In a, $\Delta R^2$ was tested against chance (28 tests per stimulus type, 7 ROIs × 4 models). In b, $\Delta R^2$ differences (each horizontal model minus each of its control models) were tested in each ROI (21 tests per stimulus type). In c, hierarchy slopes (V1, V2, V4, LOC, OFA and FFA) were tested against zero (4 tests per stimulus type). In d, slope differences (each horizontal model minus each of its control models) were tested (3 tests per stimulus type). Hedges’ g is computed against the mean of the permutation null. N is the number of subjects with the ROI identified (a, b) or with all six hierarchy ROIs (c, d).
